# Loss of PURA alters neural cell fate decisions and impairs neuronal homeostasis

**DOI:** 10.64898/2026.12.01.770491

**Authors:** Sabrina Bacher, Silvia Marcato, Carolin Ketteler, Sandra Burczyk, Avina Omidi, Lena Molitor, Ejona Rusha, Kathi Zarnack, Sarah Reschke, Stefan Krebs, Johannes Finnstein, Matthias Eder, Anne Dueck, Dierk Niessing

## Abstract

PURA syndrome is a rare neurodevelopmental disorder caused by heterozygous *de novo* mutations in the *PURA* gene, leading to intellectual disability, hypotonia, and epilepsy, amongst other symptoms. Knock-out mouse models have been published, recapitulating many of the above-mentioned hallmarks of PURA syndrome. While also the molecular functions of PURA have been partially elucidated using immortalized cell lines, its role in human neural development remains unclear. Consequently, a molecular explanation for phenotypes observed upon loss of PURA is lacking. Here, we used *PURA*-knockout (KO) human induced pluripotent stem cells (iPSCs) and isogenic controls to generate 2D neural progenitor cultures and 3D cerebral organoids. Transcriptomic profiling using bulk and single-cell RNA sequencing identified PURA-regulated RNAs critical for early neuronal development. Importantly, loss of PURA impaired neural progenitor maintenance and altered early cell fate decisions. In cerebral organoids, these defects resulted in reduced GABAergic neuron maturation alongside an excess of glutamatergic neurons and cortical hem-like cells. This loss of cellular homeostasis indicates an imbalanced excitatory-inhibitory development and a likely explanation for the neuronal abnormalities in patients, including the occurrence of epileptic seizures. In summary, our findings demonstrate that PURA is essential for early neuronal specification and neural homeostasis in early prenatal brain development.

## Background

Neurodevelopmental disorders (NDDs) affect up to 5% of the global population and include conditions such as autism spectrum disorder (ASD), intellectual disability (ID), attention-deficit/hyperactivity disorder (ADHD), and epilepsy, which frequently present as comorbidities [1,2]. These disorders impact early brain development and represent a significant public health concern. Advances in molecular diagnostics, particularly whole exome sequencing (WES) and whole genome sequencing (WGS), have been crucial in uncovering the genetic basis of NDDs. For instance, the analysis of family trios of NDD patients yielded a total of 78% previously unknown mutations [3]. Over 900 genes have since been linked to NDDs [4]. Among these identified NDD-causing genes is *PURA*, which is located on the fifth chromosome (5q31.3). Heterozygous *de novo* mutations in *PURA* are thought to result in haploinsufficiency and are known to result in the NDD PURA syndrome [5,6]. With currently over 700 cases reported globally [7], it is classified as a rare monogenetic disorder. Individuals diagnosed with PURA syndrome present mild to severe neurodevelopmental delays and intellectual disabilities, alongside symptoms such as hypotonia, epilepsy, and movement disorders, all of which vary in severity across patients [5,6,8,9].

PURA is an RNA-binding protein shown to regulate transcripts involved in key cellular processes such as immune response, mitochondrial function, autophagy, and processing body (P-body) activity [10]. Beyond PURA syndrome, PURA has also been implicated in other neurological disorders, including amyotrophic lateral sclerosis (ALS) and fragile-X-associated tremor/ataxia syndrome, highlighting the broader relevance of PURA function in various diseases [11–14]. PURA protein predominantly localizes to the cytoplasm, where it was found in stress granules [15,16], RNA-transport granules [14,17], and P-bodies [10]. While PURA’s molecular role in human immortalized cell culture and mouse neuronal cells has been the focus of recent studies [18–21], its functional importance during neural and neuronal differentiation and hence the likely cause of symptoms in patients remains poorly understood.

Early evidence for a role of PURA in neuronal function was provided by different *PURA* knockout (KO) mouse models. Homozygous *PURA* KO mice exhibited severe neurological deficits, including tremors, seizures, mobility impairments, feeding challenges, and early mortality [20,21]. While both studies disagree on details such as organ size and effect on neuronal proliferation, both models consistently show reduction and mislocalization of the neuronal protein MAP2, pointing to impaired neuronal function. Heterozygous *PURA* KO mice only displayed a subset of phenotypes, mainly limited to memory deficits and gait ataxia [22]. Considering that heterozygous patients suffer from much more severe symptoms [5,6], these reports suggest that the published heterozygous *PURA* mutant mouse model may not fully capture the severity and complexity of PURA syndrome in patients.

Unlike other NDDs, where specific mutations affecting hot-spot regions of a protein often lead to more severe symptoms than in other regions [23], PURA syndrome arises from haploinsufficiency caused by mutations across the gene, affecting almost the entire protein. These diverse mutations converge on a shared clinical phenotype. This feature makes PURA syndrome distinct from many other NDDs with mutation-specific pathologies such as Rett syndrome [24]. To better understand the cellular and molecular function of PURA, we developed a homozygous *PURA* KO cell model using CRISPR/Cas9. As PURA syndrome is caused by reduced PURA levels due to haploinsufficiency, this model provides a useful starting point to investigate PURA-dependent neurodevelopmental processes that may also be affected to some extent in the heterozygous patient situation [16]We generated the *PURA* knockout in induced pluripotent stem cells (iPSCs), which were then differentiated into neural progenitor cells (NPCs) and cerebral organoids, enabling us to model early neuronal development and investigate complex brain-like structures in 3D. To elucidate the molecular and cellular consequences of PURA depletion, we conducted bulk RNA sequencing (RNA-seq) on NPCs and single-cell RNA sequencing (scRNA-seq) on cerebral organoids. These complementary methodologies provided a detailed understanding of how PURA loss disrupts gene expression, cellular differentiation, and the structural organization of brain-like tissues.

## Methods

### hiPSC lines and maintenance

Human pluripotent stem cell line HMGU12 was derived from commercially obtained fibroblasts (anonymized neonate male donor). Usage has been approved by the LMU Ethic Commission; Nr.: 21-0552KB). Further details are available at https://hpscreg.eu/cell-line/ISFi002-A.

iPSC cell lines were maintained in StemMACS iPS-brew XF (Miltenyi Biotec) and passaged once a week at a confluency at around 90% for maintenance purposes using Accutase (Sigma-Aldrich) on Geltrex (1% in DMEM-F12, Gibco) coated culture plates. The iPSCs medium iPS-brew XF (Miltenyi Biotec) is additionally supplemented with 10 μM Y-27632 for the first 24 hours after splitting to enable single-cell dissociation.

### Fibroblast reprogramming

Reprogramming of human dermal fibroblasts was performed using the StemRNA 3rd Gen Reprogramming Kit (Reprocell), according to the manufacturer’s protocol. The RNA transfection mixture contained synthetic, unmodified RNA encoding the reprogramming factors OCT4, SOX2, KLF4, cMYC, NANOG, and LIN28A, along with immune evasion mRNAs (E3, K3, B18) and reprogramming-enhancing, mature double-stranded microRNAs from the 302/367 cluster. A total of 1.0 × 10^4^ fibroblasts were seeded in 60 mm organ culture dishes (Corning), and reprogramming was initiated the next day by lipofection of the mRNA cocktail, followed by overnight incubation. Transfections were performed daily for 3 days, and by day 9, distinct iPSC colonies had emerged.

### CRISPR/Cas9-KO Generation

Guide RNAs targeting *PURA* were identified using the gRNA design tool within Benchling (Benchling Biology Software) (gRNA1 (5’-GGCAGCGGAGCGCAGCAUCA-3’) and gRNA2 (5’-GCCAAGCUCAUCGACGACUA-3’; Hs.Cas9.PURA.1.AB (IDT))). CRISPR/Cas9 ribonucleoproteins (RNPs) were assembled using Cas9 protein, tracrRNA, and crRNA targeting the *PURA* gene. Duplexes were formed by annealing crRNA and tracrRNA at 95 °C for 5 minutes, followed by cooling to room temperature. RNP complexes were prepared by combining the duplex stock with Cas9 protein and sterile PBS, incubated at room temperature for 15 minutes, and used immediately or stored at 4 °C for up to four weeks. Two RNPs targeting distinct *PURA* loci were transfected into iPSCs using the Amaxa 4D nucleofector and the P3 Primary Cell Nucleofector Kit (Lonza). Cells were plated on Geltrex-coated plates with media supplemented with ROCK inhibitor for initial recovery post-nucleofection.

One week after nucleofection, iPSC colonies were manually picked into Geltrex-coated 24-well plates for clonal expansion. Genomic DNA from clonal lines was extracted, and the *PURA* locus was amplified via PCR. Amplicons were analyzed for length via agarose gel electrophoresis and sequenced to confirm the presence of indels. Potential genomic off-target sites for the two guide RNAs were identified *in silico* using Benchling Biology Software and Alt-R HDR Design Tool (IDT, Coralville, Iowa, USA. Accessed 12 May 2025 -https://eu.idtdna.com/site/order/designtool/index/HDRDESIGN). The top four common candidate off-target loci per guide RNA were selected for evaluation. To assess off-target editing, candidate loci were PCR-amplified from genomic DNA of the confirmed *PURA* KO line. Due to compact size of the off-target amplicons, PCR products were cloned into pCR-Blunt II-TOPO vector (Thermo Fisher Scientific, 450245) and transformed into competent *E. coli.* Isolated clonal amplicons were sequenced using the standard M13 reverse vector primer to confirm the absence of off-target indels. Functional knockout of the *PURA* gene was validated at the protein level using Western blot analysis on neural progenitor cells (NPCs) differentiated from iPSCs.

### Lineage Assay

A five-day lineage assay was performed on iPSCs to differentiate them into ectoderm, mesoderm, and endoderm, with daily medium changes. iPSCs, grown to 90% confluency on a 6-well plate, were induced for each lineage as follows: ectoderm differentiation used DMEM-F12 and Neurobasal (1:1) with B27, N2, GlutaMAX, Dorsomorphin, SB431542, and insulin [25]; mesoderm differentiation used DMEM F12 with B27 and CHIR99021 [26]; and endoderm differentiation used RPMI 1640 with B27, GlutaMAX, Activin A, CHIR99021, and sodium butyrate, with the latter concentration reduced after day 2. Differentiation progress was monitored daily by bright-field microscopy, and cells were harvested on day 5 for qPCR analysis.

### NPC differentiation 2D

NPCs were derived from iPSCs following an earlier published, neurosphere-based suspension culture protocol [27]. A 95-100% confluent 6-well plate of iPSCs was treated with Collagenase IV (2 mg/mL) for 1 hour at 37 °C. Detached cells were resuspended in DMEM-F12 medium with supplements (20% KSR, 1% NEAA, 1% GlutaMAX, 10 μM SB431542, 1 μM dorsomorphin, 0.5 μM purmorphamine, 10 μM Y-27632, and 3 μM CHIR99021), then transferred to an ultra-low attachment 6-well plate to promote neurosphere formation. After 48 hours, Y-27632 was removed, and on day 2, the medium was replaced with N2B27 (1:1 DMEM-F12 and neurobasal medium) supplemented with 0.5% N2, 1% B27 minus Vitamin A, and 1% GlutaMAX, and refreshed on day 3. On day 4, the medium was changed to N2B27 with dorsomorphin, SB431542, and 500 μM L-ascorbic acid; the medium was refreshed on day 5. On day 6, 20 ng/μL bFGF was added, and after 24 hours, the neurospheres were dissociated into smaller aggregates (200-500 cells) and plated on a Geltrex-coated 12-well plate. The next day, the medium was switched to N2B27 with dorsomorphin, SB431542, and bFGF, and refreshed every other day for one week. Finally, cells were passaged using Accutase (1:10) and re-plated on Geltrex. NPC differentiation was validated after three passages.

### Pan-neuronal differentiation of NPCs

Unguided pan-neuronal differentiation was done as described in a published protocol with minor adjustments [28]. In brief, plates were coated with 5 μg/mL Poly-L-ornithine in H_2_O for 4 hours at 37 °C, then washed with 1x PBS and coated with 5 μg/mL Laminin in H_2_O for 4 hours at 37 °C as a second matrix. The coated culture dish was washed with 1x PBS and NPCs, differentiated from iPSCs towards *NPCs*, and were split onto the culture plate. NPCs were maintained in N2B27 medium supplemented with 5 μM of dorsomorphin, 10 μM of SB431542 and 5 ng/μL bFGF until a confluency of 50-70% is reached. Then, unguided neuronal differentiation was initiated by changing the medium to DMEM-F12 + Neurobasal (1:1), supplemented with 1% B27 plus, 0.5% N2, 1% NEAA, and 1% GlutaMAX. The medium was changed every other day, and quality control for neuronal markers was performed after 1-2 weeks of maintenance in this medium.

For MEA recordings, unguided pan-neuronal differentiation was done as described in reference [29] with minor adjustments. Briefly, plates were coated with Poly-D-L-Ornithine (50 µg/mL in 150 μM borate buffer) overnight at 37°C, then washed five times with sterile water and let dry overnight under the hood with UV lights on. A second coating was performed with laminin (10 µg/mL) and fibronectin (2 µg/mL) in PBS overnight at 37°C until right before adding the cells. NPCs (passage between 5 and 10), differentiated from iPSCs, were split onto the plate and cultivated with neuron differentiation medium, which consisted of Neurobasal, supplemented with 1% N2, 2% B27 plus, 1% NEAA, 1% GlutaMAX, 10 ng/mL brain-derived neurotrophic factor, 10 ng/mL glial cell-derived neurotrophic factor, 1 µM dibutyryl cyclic adenosine monophosphate, 200 µM ascorbic acid. Medium was fully changed every two/three days for two weeks, afterwards medium was fully substituted with Brainphys and half medium change was performed twice a week. The neuronal cell culture was kept in incubation at 37°C and 5% CO_2_ for up to 7 weeks.

### 3D cerebral organoid differentiation

Cerebral organoids were generated from iPSCs using a modified protocol [30,31]. When iPSCs reached 90-100% confluency, cells were detached with EDTA and Accutase, centrifuged, and resuspended in low-FGF medium (DMEM-F12 with 20% KSR, 3% FBS, 1% NEAA, 1% GlutaMAX, ß-mercaptoethanol, Y-27632, and FGF2). Viable cells (>90%) were plated in a 96-well low-adhesion plate at 15,000 cells per well. After two days, medium was refreshed, and on day 5, switched to neural induction medium (NIM). Embryonic bodies formed by day 5 were transferred to a 24-well ultra-low attachment plate with NIM. By day 8, neuroepithelium tissue was observed, and organoids were embedded in Matrigel droplets. Solidified Matrigel-coated organoids were cultured in organoid differentiation medium (DMEM-F12, Neurobasal, N2, NEAA, P/S, GlutaMAX, B-27 minus VitA, ß-mercaptoethanol, and insulin), with medium changes every other day. On day 12, organoids were moved to a rotating bioreactor in organoid differentiation medium containing B27 with Vitamin A, cultured on an orbital shaker (80 rpm) at 37 °C, with weekly medium changes. Organoids were ready for further analysis after 32 days of differentiation.

### Immunofluorescence staining preparation

Mature day 32 cerebral organoids were prepared for cryo-sectioning and IF staining following a modified protocol [32]. Organoids were transferred to a 24-well plate, rinsed with PBS, and fixed in 4% PFA at 4 °C for 15 minutes. After two PBS washes, organoids were incubated overnight in 30% sucrose at 4 °C, then embedded in Tissue Tek O.C.T. compound and frozen using dry ice before storage at −80 °C. Cryosections were cut at 20-40 μm on a pre-cooled cryostat at −25 °C. Sections were placed on glass slides, air-dried at room temperature for three hours, and stored at −20 °C for immunostaining.

### Immunohistochemistry and imaging

For IF staining, cells were cultured on glass coverslips in a 24-well plate. Once the desired confluency was reached, cells were washed with PBS and fixed in 2% formaldehyde in PBS for 20 minutes. After three PBS washes, cells were permeabilized with 0.5% Triton X-100 for 5 minutes. Blocking was performed with 1% donkey serum in PBS-T for 10 minutes, followed by the application of primary antibodies, which were incubated for 1 hour at room temperature (RT). After three additional PBS washes (5 minutes each), secondary antibodies were applied and incubated for 1 hour at RT in the dark. Following three more PBS washes (5 minutes each), DNA was stained with DAPI (Thermo Fisher Scientific), and coverslips were mounted using ProLong Diamond Antifade reagent. Imaging was conducted using an Axio.Observer.Z1 fluorescence microscope and confocal imaging was performed with a LSM 880 Airycan confocal microscope. Primary and secondary antibodies used are listed in Supplementary Table S6.

### Quantitative real time (qRT)-PCR

During the qPCR procedure, RNase-free tubes, pipette tips, and equipment were used to prevent RNA contamination, and all surfaces were pre-treated with RNase Away. Total RNA was extracted by resuspending cell pellets in 1 mL TRIzol reagent, followed by the addition of 200 μL chloroform. The sample was mixed by vortexing and centrifuged at 12,000 g for 15 minutes at 4 °C. The upper phase was transferred to a new tube, combined with 500 μL of isopropanol, and stored overnight at −20 °C. The following day, the precipitated RNA was centrifuged, washed twice with 70% ethanol, air-dried, and dissolved in 50 μL DEPC water. RNA concentration and purity were assessed using NanoDrop to verify 260/280 and 230/260 ratios, and residual DNA was removed with a Turbo DNA-free Kit according to the manufacturer’s instructions. For the qPCR measurement, complementary DNA (cDNA) was synthesized from the purified RNA using PrimeScript RT Master Mix. The qPCR reaction was set up on a 96-well plate with SYBR Green Master Mix, 1-20 ng of cDNA, and 10 mM forward and reverse primers, reaching a final volume of 25 μL with DEPC water. The plate was sealed, centrifuged, and then placed in a LightCycler 480. The SYBR Green program was run with 40 cycles, and each gene target was measured in technical and biological triplicates. Gene expression differences were evaluated using the ΔΔCt method, normalized to housekeeping genes *GAPDH* and *RPL32*, and expressed as fold change (FC) by calculating the negative exponentiation of base 2 for the conditions being compared, providing a clear representation of relative gene expression between sample groups. Statistical analysis was performed on log2-transformed fold changes compared to 0 with two-sided one-sample t-test. Primers used for qPCR experiments are listed in Supplementary Table S7.

### Single-cell RNA sequencing on day 32 cerebral organoids

#### Single-cell dissociation and FACS for scRNA-seq

For scRNA-seq, four mature day 32 organoids were used of WT and *PURA* KO condition. For sample preparation, a single-cell suspension was generated from the organoids by transferring organoids into a 15 mL falcon tube and washing them in pre-warmed 1xPBS for 5 minutes at 37 °C. Subsequently, the organoids were incubated in Accutase at 37 °C for 15 minutes and gently resuspended in 1x PBS containing 0.5% BSA through pipetting up and down with a 1000 μL pipette. The suspension of cells was centrifuged for 5 minutes at 1100 rpm at 4 °C. Subsequently, the pellet was re-suspended again in 1 mL of 1x PBS along with 0.5% BSA. In addition, the cells were passed through a 40 μm strainer (Falcon) twice, to ensure a uniform single-cell suspension. To enrich for viable cells, staining with PI was performed and cells were sorted on singlets and live cells (PI channel) using the SH800S cell sorter (SONY Biotechnology). Cell viability and concentrations were assessed using Trypan blue with a cell counter (Countess II, Thermo Fisher Scientific). Viability exceeded 95% in both samples after cell sorting, thereby meeting the threshold for proceeding with the scRNA-seq library preparation from 10x Genomics.

#### Single cell library preparation and sequencing

Single-cell RNA libraries were prepared using the Next GEM single cell 3’ v3 Library & Gel Bead Kit (10x Genomics) with a target of 10,000 cells per sample (*PURA* WT and KO) on a Chromium controller. Libraries were processed according to the manufacturer’s instructions and sequenced using an SP Chip Kit on a NovaSeq6000 (Illumina). A sequencing depth of 43,000 reads per cell and a mean of 3,900 genes detected per cell were reached.

#### Western Blot

Cell pellets were lysed in RIPA buffer with protease inhibitors, and protein concentration was determined via BCA assay. Equal protein amounts (10–50 μg) were denatured with NuPAGE loading dye at 70°C. Proteins were separated using a NuPAGE 4–12% Bis-Tris gel and transferred to a PVDF membrane at 30V for 90 minutes. The membrane was blocked in 1% casein in PBS-T, incubated overnight with primary antibodies, then washed and incubated with secondary antibodies. Detection was done using Amersham ECL Prime reagents, and imaging was performed with the Fusion SL 4 device. Signals were compared with unpaired two-sided Welch’s or Mann-Whitney test depending on the result from the Shapiro test.

#### MEA recording and data analysis

To record spontaneous neuronal activity, Multiwell-MEAs were used (24W700/100F-288, Multi Channel Systems MCS GmbH). Wells were coated and NPCs differentiated as described previously. Spontaneous activity after seven weeks of differentiation was recorded for five minutes (after an acclimatization period of ten minutes) using the Multiwell-MEA-System and Multiwell-Screen software (version 1.11.2.0), (Multi Channel Systems MCS GmbH). Recordings were acquired in a carbogen gas (95% O_2_/5% CO_2_) atmosphere at 37°C, high- and low-pass filtered at 0.3 and 3.5 kHz, respectively, and sampled at 20 kHz. Offline detection of action potentials was conducted with Multiwell-Analyzer (version 2.0.6.0) using a detection threshold of ±5x standard deviation of the background noise. Bursts were detected using the following settings: minimum 5 spikes per burst, 50 ms minimum burst duration, 50 ms maximum interval to start and end a burst. Lastly, only electrodes exhibiting at least 0.05 Hz (3 spikes per minute) were considered active and used for analysis. Three biological replicates per condition, with 3 wells each, were included in the experiment. Spike rate and burst rate were averaged across active electrodes in each well. Normality was assessed with the Shapiro test, as data were not normally distributed, groups were tested with a two-sided Mann-Whitney U test.

### Data analysis

#### Quantitative analysis of immunofluorescence images

IF image analysis was performed using Fiji software to quantify granules and determine cell numbers. DAPI channels were processed using auto-thresholding and particle analysis to count cells. Granules were quantified similarly, with a particle size range of 40-200 pixels and circularity of 0.1-1.00. Biological triplicates and four confocal images (20x magnification) were used per condition. Signal intensities were analyzed by subtracting background noise, and the integrated intensity was measured and normalized to cell number. Unpaired two-sided Welch’s t-test was performed to compare the signals.

#### Size Analysis of cerebral organoids

Organoid size was analyzed using Fiji software. Ten images per condition at each differentiation time point were captured at 5x magnification. Organoids were delineated using the freehand selection tool, and measurements of area, shape, and size were recorded. The size of organoids was also estimated using the oval tool. For day 24 and day 32 organoids, multiple images were taken and merged using the Stitching plugin in Fiji.

### Transcriptomics data analysis

#### Galaxy analysis and significant hit discovery (bulk RNA sequencing)

RNA-seq data was processed on the Galaxy platform [33]. Quality control was conducted using FastQC, and reads were mapped to the human genome (GRCh38.p13) using STAR. Gene expression was analyzed with htseq-count. Differential gene expression analysis was performed in R using DESeq2 with a significance threshold of adjusted p-value < 0.05. Log2 fold changes were shrunk to eliminate low-abundant genes. The analysis was visualized in R using ggplot2.

#### Gene ontology analysis

Gene ontology (GO) enrichment analysis was performed in R using the HypeR package for GO Biological Process (C5). Genes with padj < 0.05 and |log2FC| ≥ 1 (unshrunken values) were analyzed separately for upregulated and downregulated genes. Enrichment was performed using all genes tested by DESeq2 that had a gene symbol as background. GO terms with a False Discovery Rate (FDR) < 0.05 and more than 100 genes were considered significant, the 15 most significant terms are shown ordered by the ratio of overlapping genes to gene-set size.

#### Single-cell RNA sequencing data analysis

Single-cell RNA sequencing data was aligned to the human genome (GRCh38.p13.v43.1) using Cell Ranger 7.1.0 (10X Genomics). Quality control and analysis were performed with Seurat 4 [34], filtering cells with over 500 and under 7,000 genes detected, and mitochondrial gene content under 10%. A total of 8,481 cells (WT) and 9,152 cells (*PURA* KO) were used. Cell-cycle scores were computed using Seurat’s CellCycleScoring function. During SCTransform, mitochondrial content, S.Score, and G2M.Score were regressed out to reduce clustering driven predominantly by cell-cycle phase. The resulting SCT assay was used for integration, dimensionality reduction, and clustering. For differential expression analyses, the default assay was reset to RNA, the RNA assay was log-normalized, and marker detection was performed on this non-regressed RNA expression matrix. Data integration and PCA (40 components) were performed. Cell populations and marker genes were identified using the “FindAllMarkers” function in Seurat. Cluster assignment was confirmed through comparison with gene markers in public databases and publications. Single-cell trajectory analysis was done with Monocle3 [35]. Differential gene expression analysis per cluster was based on a Log2 fold change > ±0.5, with genes expressed in more than 50% of cells. Data visualization and analysis were done using additional R-packages (SeuratExtend [36] pheatmap, dplyr, ggplot2, etc.).

#### Overlap with publicly available datasets

Differentially expressed genes from bulk RNA-seq and scRNA-seq were compared with publicly available data sets for PURA target analysis, using iCLIP data for PURA RNA-binding targets [19]. Functional annotation was performed with GeneCards, Protein Atlas, String-pathway analysis, and GenMania to explore common functions and pathways of differentially expressed genes.

#### Schematic drawings

Schematic drawings in figures were generated using Biorender (license number IRICKYOB).

## Results

### Generation and validation of a *PURA* KO model in iPSCs

To generate a human cell-based model to study the consequences of PURA loss during neurodevelopment, we used wild-type (WT) human iPSCs derived from human dermal fibroblasts of a healthy male individual (https://hpscreg.eu/cell-line/ISFi002-A) and subsequently deleted *PURA* using CRISPR/Cas9, before further neural differentiation in 2D and 3D (Figure 1A, B). The resulting deletion of 625 bp included the *PURA* start codon as well as PUR repeats I-II (Figure 1A). The *PURA* knockout (KO) was evident on DNA, RNA and protein level shown by Sanger sequencing, quantitative RT-PCR, Western Blot, and immunofluorescence (IF) analysis (Figure 1C-F). Stem cell characteristics were maintained in both cell lines as shown by the expression of pluripotency markers (Figure 1G, S1) and their ability to differentiate into all three germ layer cell lineages (Figure S1). Furthermore, the generated isogenic *PURA* KO cell line had an ordinary cell morphology and karyogram (Figure S2A, B). The four predicted most likely genomic off-target loci per guide RNA were sequenced and revealed no off-target indels (Figure S2C).

**Figure 1.**
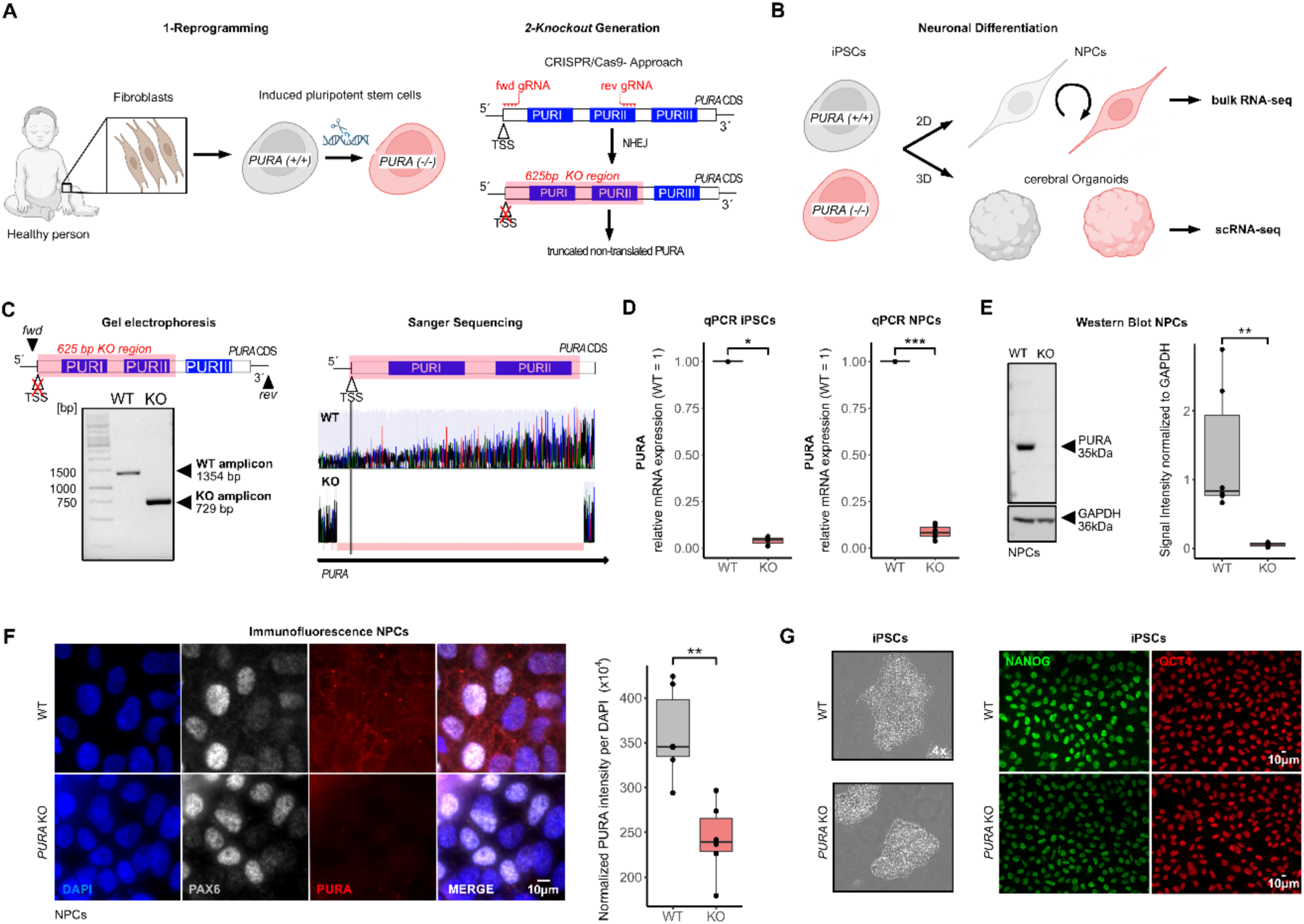
Generation and validation of *PURA* KO cell line using CRISPR/Cas9. **(A)** Schematic of wild type iPSCs generation from human dermal fibroblasts. *PURA* deletion was introduced using CRISPR/Cas9 with two guide RNAs (fwd and rev) targeting loci near the start codon and PUR-repeat I and II. This resulted in a non-translated open reading frame of *PURA*. **(B)** Wild-type and *PURA* KO iPSCs (−/−) were differentiated as 2D culture into NPCs for bulk RNA-seq and as 3D culture into cerebral organoids for scRNA-seq. **(C)** Validation of KO via PCR (KO: 729 bp; wild-type: 1354 bp) and by Sanger sequencing, confirming sequence deletion. **(D-F)** Further KO validation by qPCR in iPSCs (n = 3) and NPCs (n = 3 independent differentiations, two passages each) (D), Western blot (WB) in NPC (n = 3 independent differentiations, two passages each) (E), and IF staining in NPCs with primary antibodies against PURA (red) and PAX6 (grey) (F), including quantification (right, n = 3 independent differentiations, two passages each). **(G)** Morphological analysis of iPSCs confirming normal morphology and expression of pluripotency markers NANOG and OCT4. Figures A and B were created with Biorender. P values of qPCRs were generated from two-sided one sample t-test. P values of western blot were generated from two-sided Mann-Whitney test. P values of IF staining quantification were generated from unpaired two-sided Welch’s t-test. * = p-value< 0.05, ** = p-value< 0.01, *** = p-value< 0.001.

### PURA expression increases during early neural differentiation

To gain a better understanding of the function of PURA during human neural development, we differentiated WT iPSCs into NPCs and subsequently into neurons (Figure 2A-D, Figure S3). We first examined the subcellular localization of PURA in these cell types by using an in-house generated, paralog-specific PURA antibody that has been validated previously [10]. In OCT4-positive iPSCs, in PAX6-positive NPCs as well as in MAP2-positive neurons, PURA was observed to localize mainly to the cytoplasm (Figure 2A), where certain subcellular regions showed higher, granule-like intensities. In neuronal cells, the PURA-positive cytoplasmic granules preferentially localized to the MAP2-positive dendritic extensions (Figure 2A). Given the previously reported role of PURA in the directional transport of transcripts [14,17,37,38], these foci could potentially be mRNA-transport granules. In addition, the PURA signal was detected in nuclear granules, consistent with previous findings suggesting it might associate with paraspeckles [10,39] (Figure 2A). Furthermore, a significant increase in PURA protein levels was observed during the early differentiation of iPSCs towards NPCs (Figure 2B). Upon further unguided pan-neuronal differentiation, the levels of PURA protein remained upregulated.

**Figure 2.**
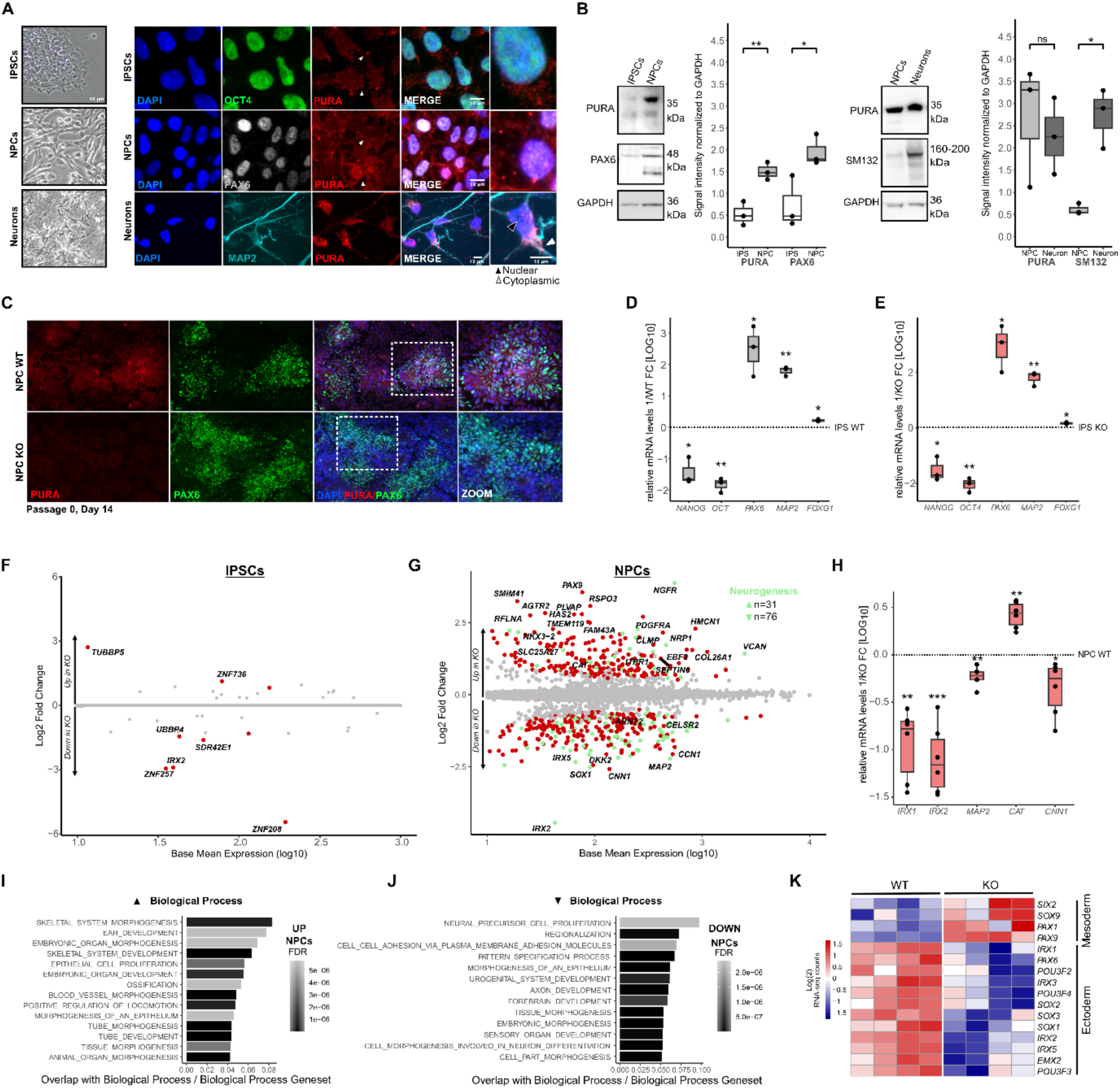
Role of PURA in early neural differentiation of 2D cultures. **(A)** Bright-field images of iPSCs, neural progenitor cells (NPCs), and neurons, with corresponding IF images showing PURA’s localization (red). Cell types are identified through OCT4 for iPSCs (green), PAX6 for NPCs (grey), and MAP2 for neurons (cyan). Nuclear and cytoplasmic granules are indicated by arrows. **(B)** Western blot analysis of iPSCs, NPCs, and neurons with PURA, PAX6 (NPC marker), and SM132 (neuronal marker) antibodies and GAPDH (control). Quantification is shown on the right (n = 3 biological replicates). **(C)** IF images validating NPC identity in wild-type (WT) and *PURA* KO cells, showing PAX6-positive (green) rosettes and PURA (red). **(D-E)** qPCR analysis of RNA levels of *NANOG*, *OCT4*, *MAP2*, and *PAX6* in NPCs relative to their expression in iPSCs confirmed differentiation in WT (D) and KO (E) cells (n = 3 independent differentiations). **(F-G)** Bland-Altman plots showing differentially expressed genes in WT vs. KO for (F) iPSCs and (G) NPCs, RNAs involved in neurogenesis are labeled in green. Differentially expressed genes (DEG, p < 0.05, Benjamini-Hochberg correction) are highlighted in red. **(H)** qPCR validation of selected DEGs in NPCs (n = 3 independent differentiations, two passages each). **(I-J)** Gene ontology terms for biological processes that were significantly (I) downregulated or (J) upregulated in NPCs upon *PURA* KO. **(K)** Heatmap of selected transcription factors in different RNA-seq samples (n=4), highlighting changes in mesodermal and ectodermal factors in *PURA* KO NPCs. Red indicates upregulation, blue downregulation. Values represent Log2-transformed raw RNA-seq count. P values of qPCRs were generated from two-sided one sample t-test. P values of western blot were generated from unpaired two-sided Welch’s t-test. * = p-value< 0.05, ** = p-value< 0.01, *** = p-value< 0.001.

Collectively, our findings demonstrate that while PURA maintains its subcellular localization from iPSCs to NPCs and onward to neurons, its protein levels increase during early differentiation to NPCs and are maintained in pan-neuronal cells. This suggests a higher importance of PURA in neuronal cell types compared to the earlier, undifferentiated pluripotent stem cells.

### *PURA* knockout alters early neural differentiation towards NPCs

To study the function of PURA during early neural differentiation, we compared changes in gene expression in iPSCs as well as in NPCs upon genomic loss of *PURA* (Figure 2C-K; Supplementary Tables S1 and S2). A transcriptome-wide analysis of undifferentiated iPSCs revealed that only a small number of transcripts underwent significant changes (Figure 2F). This limited impact on the transcriptome is consistent with the observed low abundance of PURA in iPSCs (Figure 2B, F).

When differentiating WT and *PURA* KO iPSCs into NPCs [40], the pluripotency markers (*OCT4*, *NANOG)* were significantly downregulated, while neuronal progenitor markers (*PAX6, MAP2*) and the forebrain marker *FOXG1* were upregulated both in WT and KO condition (Figure 2C-E). However, we saw that the transcriptome of *PURA* KO NPCs differed considerably from the WT samples (Figure 2G). One of the most significantly downregulated genes in *PURA* KO NPCs was *IRX2*, a transcription factor that was already identified as a downregulated factor in the KO iPSC transcriptome (Figure 2F-H). Further Iroquois-class homeodomain family members *IRX1*, *IRX5*, and *IRX3* were also downregulated in *PURA* KO NPCs. These transcription factors are involved in various processes of early embryonic development, comprising heart, lung, kidney, pancreas, gonad and limb development. With a particular focus on the nervous system, they are involved in pro-neural gene expression, with importance for neural plate and early neural crest induction but also in late cell specification [41–44]. Additionally, *PURA* KO NPCs showed significant downregulation of genes associated with NPC maintenance and proliferation (*PAX6*, *SOX2*, *SOX3*, *SOX11*, *SOX21)* and factors involved in overall neurogenesis (Figure 2G, K, highlighted in green). On the other hand, some of the most upregulated genes in *PURA* KO NPCs play roles in neural crest development (*PAX9*, *TWIST1*, *SOX9*, and *PDGFRA*) [45,46] and in neuronal differentiation and cell survival (growth factor receptor; *NGFR*). The downregulation of *IRX1, IRX2, MAP2*, and *CNN1*, as well as the upregulation of *CAT* in KO, could be further validated using an orthogonal approach in qPCR experiments (Figure 2H).

Consistently, gene ontology (GO) analysis revealed processes to be downregulated upon *PURA* KO that are associated with neural precursor cell proliferation, regionalization, forebrain development, gliogenesis, and cell-cell signaling by WNT (Figure 2J; Supplementary Table S3). Upregulated genes are involved in non-neuronal biological processes such as skeletal system development, heart morphogenesis and ossification (Figure 2I; Supplementary Table S4).

To better understand which gene-regulatory pathways are affected in KO NPCs, we analyzed PURA-dependent RNAs encoding transcription factors (Figure 2K). We observed upregulation of several mesoderm-associated transcription factors (*SIX2, SOX9, PAX1, PAX9*) [47,48], while downregulated genes encoding transcription factors included *SOX1/2/3* RNAs as well as *POU3F4*, *POU3F2*, and *EMX2,* which are all linked to neural development [49,50] (Figure 2K). Together, the analysis revealed that loss of PURA changes early neural differentiation by altering the expression of key transcription factors, leading to impaired neural progenitor identity and aberrant upregulation of transcription factors associated with non-neural developmental programs. This highlights PURA’s essential role in maintaining proper neural lineage commitment and function in early neural development.

### *PURA* knockout leads to dysregulation of differentiation markers in cerebral organoids

To model the complex cellular environment and neurodevelopmental processes of the human brain, we expanded our study from 2D-cell culture to 3D-cerebral organoids differentiated from WT and *PURA* KO iPSCs. Brain organoids are well suited to recapitulate neural and neuronal differentiation processes and the dynamic self-organization that take place during human brain development [51]. In contrast to region-specific organoids, such as forebrain, midbrain, or hindbrain organoids, cerebral organoids recapitulate multiple brain regions and cortical layering, providing a comprehensive model for studying complex human brain development. This is particularly relevant for neurodevelopmental disorders such as PURA syndrome, for which no single brain region has yet been definitively linked to the pathology. Therefore, cerebral organoids were chosen over region-specific models to enable a more comprehensive assessment of PURA loss across diverse brain regions under controlled, isogenic conditions.

Whole-brain organoids were differentiated for 32 days using an unguided differentiation protocol [32,52], with key milestones including the formation of neuroepithelial tissue by day 12, as well as continuous growth, reaching up to 3 mm^2^ in area (Figure 3A, B). In WT organoids, neuroectodermal tissue begins to form on day eight, marked by brighter outer layers, and the neuroepithelial tissue becomes more pronounced by day 12 (Figure 3A). IF staining of cryosections from day 32 organoid revealed MAP2-positive outer regions marking the cortical plate region (CP) (WT in Figure 3C, E, F). These WT cerebral organoids also showed a FOXG1-positive forebrain area, as well as proliferating progenitors (SOX2 and PAX6 positive), confirming successful differentiation (WT in Figure 3D). As in 2D NPCs and neurons, PURA was localized in cytoplasmic granular regions (Figure 3E). Co-staining with MAP2, SOX2, and FOXG1 showed that PURA intensity was similarly high across the various regions of the cerebral organoid. These regions included the cortical plate (MAP2-positive), the SOX2-positive ventricular zone (VZ) containing radial glial cells, as well as the forebrain regions, indicated by FOXG1 co-staining (Figure 3D, E).

**Figure 3.**
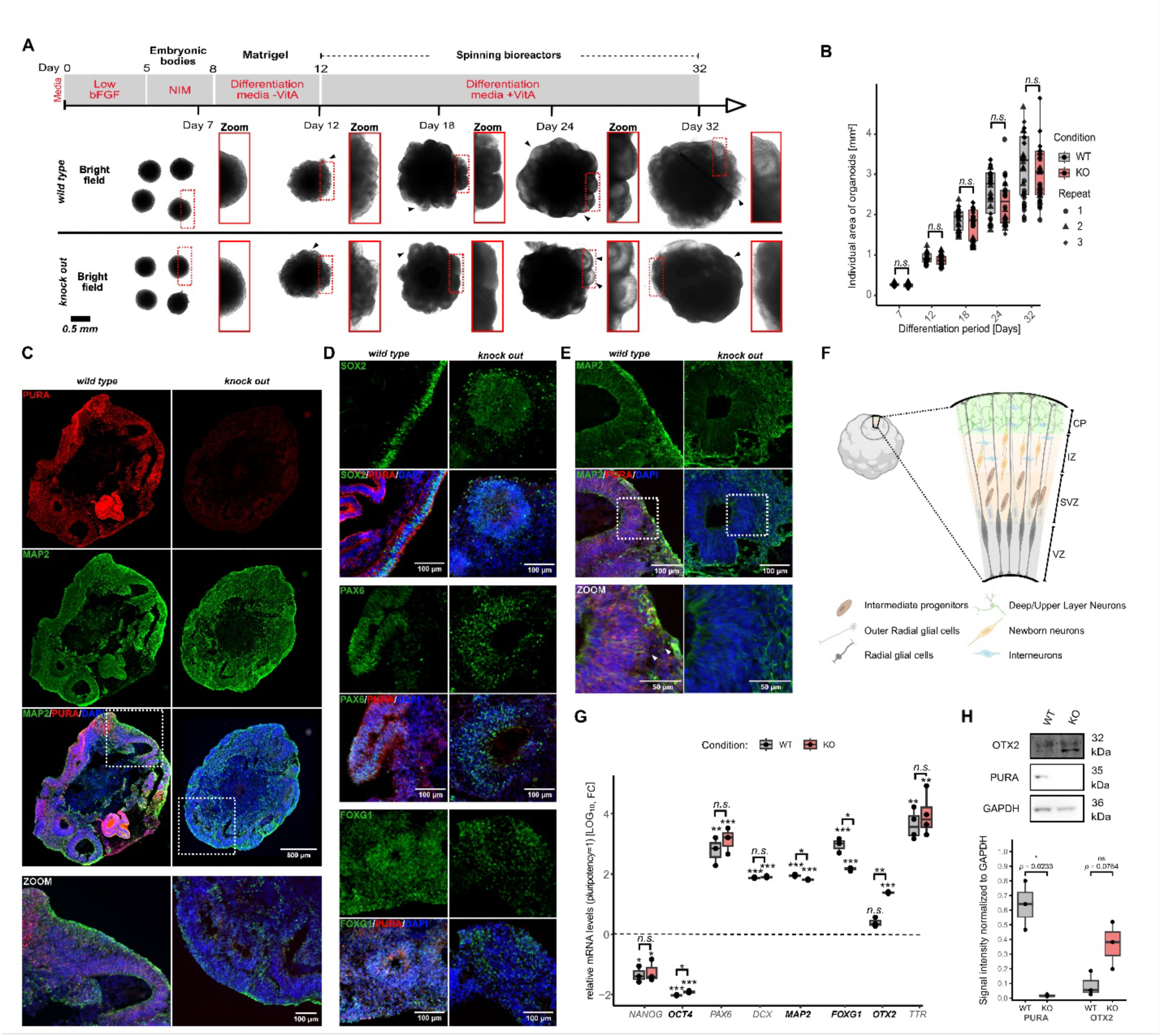
Generation and validation of WT and *PURA* KO cerebral organoids. **(A)** Morphology of WT and *PURA* KO organoids at different time points (day 7, day 12, day 18, day 24, and day 32). Scale bar, 0.5 mm**. (B)** Size analysis of WT and KO organoids over 32 days differentiation period showing no significant differences between organoid areas at different time points (mm^2^). **(C-E)** Co-stainings of whole organoid cryosections (C) and closeups (D, E) with regional markers (green), PURA (red), and DAPI (blue). (C) Whole WT and KO organoid cryosections show the spatial organization within the organoids. (D) Co-stainings with the progenitor marker SOX2 and PAX6 as well as with the forebrain marker FOXG1. (E) Co-stainings of PURA and the neuronal marker MAP2 showing neurons in WT and KO organoids and PURA granules indicated by arrows. **(F)** Cartoon illustrating the layered organization of cells in cerebral organoids, beginning with the innermost ventricular zone (VZ), where radial glial cells reside and act as neural stem cells and scaffolding for neuronal migration. Surrounding the VZ is the subventricular zone (SVZ), where intermediate progenitor cells emerge from outer radial glial cells. Moving outward, the intermediate zone (IZ) contains early-born neurons and migrating interneurons. The outermost layer, the cortical plate (CP), is composed of mature neurons organized into deep and upper cortical layers, reflecting the developing structure of the human cerebral cortex. **(G)** Validation of differentiation of day 32 organoids normalized to iPSC levels (Log10FC). Comparison of differentiation between WT and KO day 32 organoids revealed considerable differences (n=3 independent differentiation). *P*-values generated from unpaired two-sided Student’s *t-test*. * = *p-value*< 0.05, ** = *p-value*< 0.01, *** = *p-value*< 0.001. **(H)** Representative Western blot and quantification of OTX2 and PURA protein levels in WT and *PURA* KO organoids, normalized to GAPDH. Three organoids were pooled per sample (n = 3 independent pools per genotype from one differentiation). P-values were determined using two-sided Welch’s t-tests.

When comparing WT and *PURA* KO cerebral organoid development up to day 32, no significant differences were observed in morphology (Figure 3A), size (Figure 3B), or the progression of neuroepithelial and neural tissue formation. IF staining of cryosections from day 32 KO organoids revealed the existence of WT-like MAP2-positive outer regions, a forebrain area with FOXG1-positive expression albeit with reduced levels, as well as proliferating progenitors, marked by SOX2 and PAX6 (Figure 3 C-E). In summary, no major structural differences between WT and KO cerebral organoids were observed, indicating that the overall morphology may not be affected by the loss of PURA function.

Quantitative assessment of the abundances of a larger panel of pluripotency markers comparing day 32 organoids to the iPSC state revealed a general downregulation of the pluripotency marker *NANOG* and *OCT4* in both WT and *PURA* KO organoids during differentiation, while neuronal markers *MAP2 and DCX*, the neural progenitor marker *PAX6*, the forebrain marker *FOXG1*, and the choroid plexus marker *TTR* were upregulated in both conditions (Figure 3G). This finding is consistent with the previous observation of similar morphologies between WT and KO organoids. Strikingly though, *PURA* KO organoids exhibited significantly lower expression levels of *MAP2* and *FOXG1*, and conversely upregulated pluripotency marker *OCT4* as well as midbrain and choroid plexus marker *OTX2* (Figure 3G). Consistent with these findings, OTX2 protein levels were approximately four-fold higher in *PURA* KO organoids than in WT organoids (Figure 3H).

In summary, both WT and *PURA* KO iPSCs differentiated into cerebral organoids with similar morphological progression but marked differences in specific markers. Higher expression of pluripotency and midbrain markers and lower expression of a general neuronal and a forebrain marker hinted at changes in neural differentiation upon loss of PURA.

### A fine-grained set of markers to distinguish cell types in cerebral organoids

The observed differences in the expression of several neuronal markers without detection of larger morphological changes (Figure 3) indicated rather subtle alterations of neural differentiation upon *PURA* KO. Since such differences could potentially affect a relatively small percentage of the cell populations, stochastic approaches such as bulk RNA-seq might not be suitable as diagnostic tool. To overcome this potential limitation, we performed single-cell RNA sequencing (scRNA-seq) on day 32 WT and *PURA* KO cerebral organoids (Figure 4A, B). Four cerebral organoids (day 32) from each condition were pooled, dissociated into a single-cell suspension, and sorted via FACS to achieve a viability rate of over 95% (Figure S4). The pools were used to generate two scRNA-seq libraries using the Chromium technology (10x Genomics). After sequencing and quality control, we could analyze 8,481 cells in the WT and 9,152 cells in the KO condition (17,633 cells in total). Using Seurat, we performed normalization, integration of both data sets, and dimensionality reduction (Figure S5) [53], followed by clustering (KNN graph-based clustering, using the first 40 principal components; resolution 0.4) and marker gene identification. The detected clusters were then systematically assigned to cell types according to published and well-known marker genes [54–61], yielding 16 clusters which represent the main cell types of progenitor cells, intermediate states as well as terminally differentiated neurons (Figure 4C, D, Figure S6).

**Figure 4.**
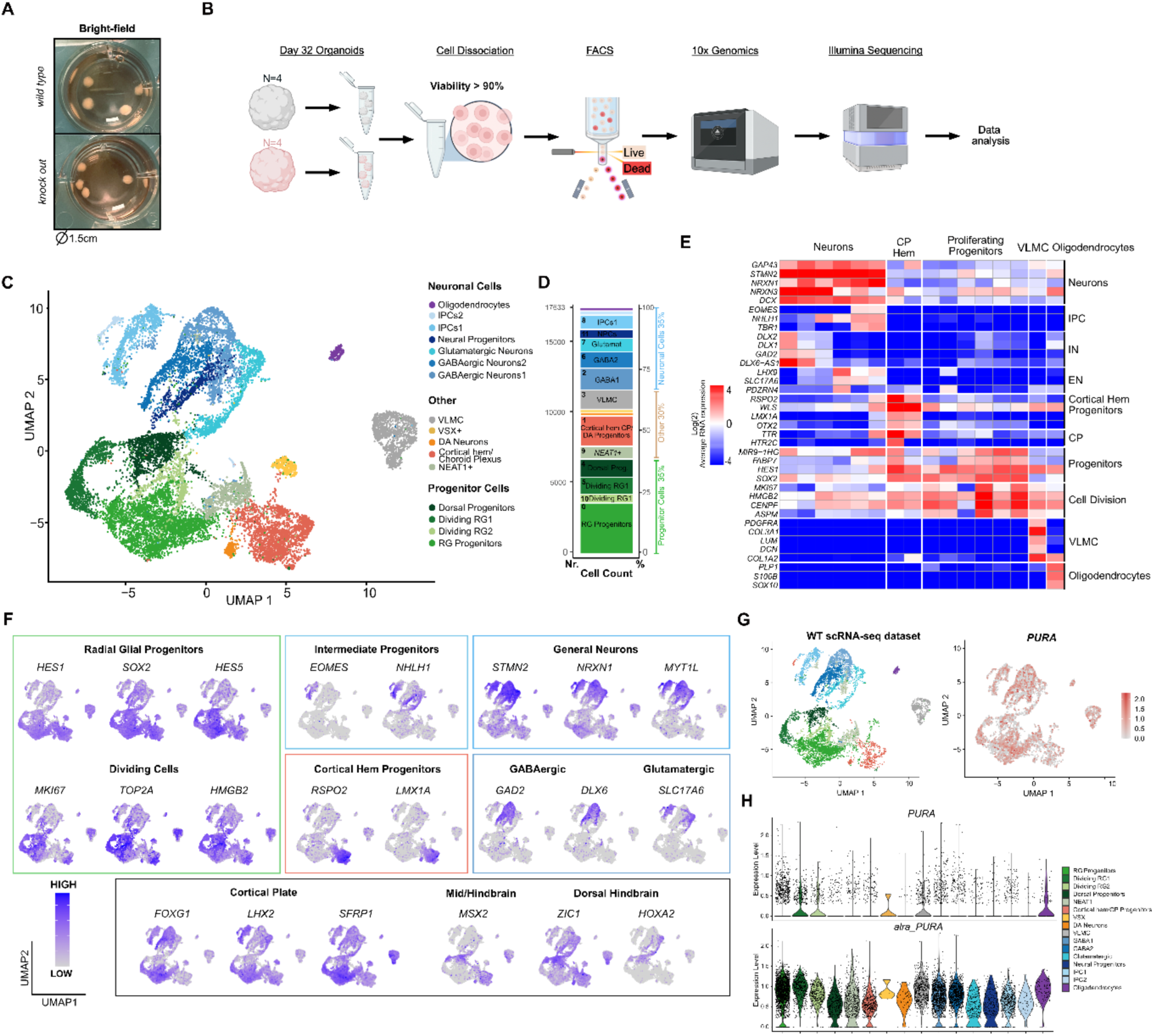
ScRNA-seq experimental setup and cell-type assignment using an expanded set of markers. **(A)** Photograph of WT and KO organoids in a 24-well plate (n=4; diameter of each well: 1.5 cm). **(B)** Workflow of scRNA-seq experiment starting with cell dissociation into single-cell suspension. After FACS sorting with propidium iodide (PI), RNA library preparation was done with a 10x Genomics 3’ assay, followed by Illumina sequencing and data analysis. **(C)** Uniform Manifold Approximation and Projection (UMAP) plot of WT and *PURA* KO organoids. 16 different cell types were identified, including neuronal and progenitor cells. **(D)** Stacked bar plot depicting cell numbers per cluster of all sequenced cells (n=17,633). **(E)** Heatmap of marker gene expression in different clusters and cell types (Log2 of average expression). **(F)** Feature plots of enriched marker genes in different cell types (upper and middle panels) and organoid regions (lower panel). **(G)** UMAP distribution of cell types in WT organoids (left) and *PURA* RNA expression in WT organoids shows uniform, low-level expression without strong enrichment in a specific cell type (right). **(H)** Violin plots of *PURA* expression levels across different clusters without (upper) and with (lower) imputation.

Progenitor cells included radial glial cells, expressing *HES1*, *SOX2* and *HES5*, with an abundant subset of actively dividing radial glial cells (*MKI67, TOP2A, HMGB2*), intermediate progenitor cells (IPCs), and dorsal progenitors (Figure 4C-F) [62,63]. Notably, intermediate progenitor markers (*NHLH1, EOMES*) and a glutamatergic neuronal marker (*SLC17A6*) were expressed in IPCs, suggesting a transitional state. We also identified a population of cortical hem progenitors (*RSPO2, LMX1A*), with a subset also expressing choroid plexus markers (*TTR, HTR2C*) (Figure S7A) [64–66]. General neurons were divided into excitatory glutamatergic (*SLC17A6*) and inhibitory GABAergic subtypes (*GAD2, DLX6*) (Figure 4E, F). Alongside neuronal populations, a small cluster of oligodendrocytes (*SOX10, PLP1*, *S100B*) and vascular leptomeningeal cells (VLMCs*; COL1A2, LUM, PDGFRA*) were detected (Figure 4E, Figure S7A). Additionally, certain clusters lacked clear cell type identity, such as a *NEAT1-*positive population and a *VSX2*+ cluster expressing retinal markers. Neuronal cell clusters, including cortical hem neurons, were post-mitotic (G1 phase), indicating maturity. In contrast, progenitor cells remained mitotically active, reflecting ongoing cell division and renewal, as expected (Figure S8A-C), further validating our cell-type assignment. Furthermore, the top 10 cell type-specific markers identified from the combined dataset (WT and *PURA* KO) were nearly identical to those from the *PURA* KO dataset alone, demonstrating that cell type classification was not confounded by PURA-dependent transcriptomic alterations (Figure S7B-C). Brain region markers revealed distinct developmental areas within the organoids, providing further insight into their regional specialization. These included the cortical plate (*FOXG1, LHX2, SFRP1*), the hindbrain/midbrain (*MSX2*) regions as well as the dorsal hindbrain (*ZIC1, HOXA2*) (Figure 4F). Consistent with our prior IF stainings (Figure 3C), *PURA* expression was uniform and relatively low across different cell types, with no specific enrichment observed in any particular cell type (Figure 4G, H). When inspecting both datasets individually, differences in cell-cluster composition between WT and KO became apparent (Figure 4G, Figure S7B), prompting us to analyze the cellular composition of these organoids in more detail.

### Imbalance of cell type composition in *PURA* KO cerebral organoids

With the ability to distinguish a larger set of progenitor and neural cell types, we next addressed the differences of cellular composition between WT and *PURA* KO organoids. At first glance, a distinct decrease in terminally differentiated GABAergic neurons was visible in *PURA* KO organoids (Figure 5A-C). Indeed, quantification of cell populations revealed a decrease in GABAergic neurons (−19.9%), while other populations, such as cortical hem/choroid plexus progenitors (+13.9%), became more abundant, indicating a shift toward a less differentiated state (Figure 5C, D). The reduction in GABAergic neurons suggested a functional disruption, possibly impacting inhibitory signaling and network development in the *PURA* KO condition. Additionally, the observed increased abundance of glutamatergic neurons further exacerbates the imbalance between inhibitory and excitatory neuronal populations. In the context of the PURA syndrome, this was especially intriguing, as it had been shown before that variation in the ratio of excitatory and inhibitory neurons (E/I ratio) can result in neurological disorders [67–69].

**Figure 5.**
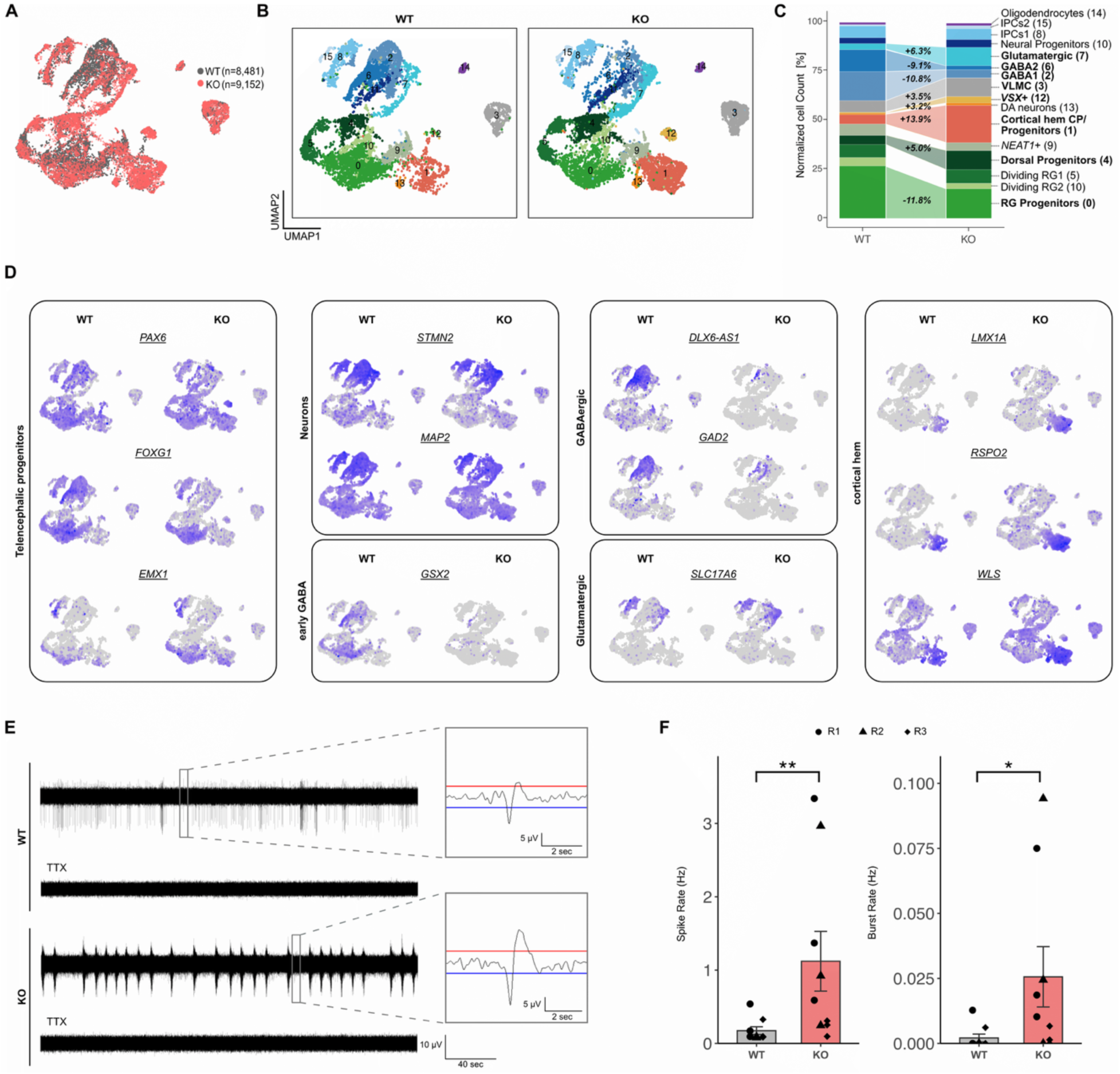
*PURA* KO alters cell type composition in cerebral organoids and increases neuronal activity. **(A)** UMAPs displaying an overlay of WT (black; n = 8,481) and KO (red; n = 9,152) condition. **(B)** Separate UMAPs of WT and KO scRNA-seq datasets with 16 different cell clusters. **(C)** Bar plot of normalized cell counts (in %) in WT and KO data highlighting changes in abundance for each cluster between conditions. **(D)** Comparison of the cell region and cell type-specific markers in WT and KO data. **(E)** Representative recording traces of spontaneous activity recorded in WT and *PURA* KO neurons. Recordings were performed for 5 min. **(F)** Quantification of spike rate and burst rate per well, each dot represents one well with active electrodes averaged. P values were generated with two-sided Mann-Whitney U test. *= p-value< 0.05, **= p-value< 0.01, ***= p-value< 0.001.

To functionally validate our scRNA-seq data quantification and the observed E/I misbalance, we performed functional experiment using the multielectrode array (MEA) technique, yielding information about population-wide spontaneous firing activities of neurons. To this end, NPC *PURA* WT and KO were differentiated to pan-neuronal culture in an unguided manner (protocol adapted from [29]). After seven weeks of differentiation, spontaneous activity was recorded, demonstrating the typical shape of action potentials recorded in an extracellular manner, while control recordings confirmed that firing vanishes in the presence of tetrodotoxin (TTX) (Figure 5E). Compared to WT cells, the *PURA* KO cultures showed significantly higher spike rates (mean 1.12 Hz *vs* 0.175 Hz) and burst rates (mean 0.025 Hz *vs* 0.002 Hz) (for median value, see Figure 5F). These results indicate increased spontaneous activity in *PURA* KO neuronal networks.

Since the E/I misbalance could at least in part be due to differentiation abnormalities, we assessed the neuronal expression profiles with regards to their cell-cycle states. Overall, *PURA* KO organoids contained fewer post-mitotic cells, primarily GABAergic neurons, with only 27% classified as neurons compared to 39% in WT conditions (Figure S8A). These findings indicate a disruption of cellular homeostasis, here referring to the balanced allocation of cell populations within the organoids. Of note, this observation is in line with our qPCR experiments of *PURA* KO cerebral organoids (Figure 3G), where we saw reduced levels of *FOXG1* and *MAP2* mRNA. Instead, post-mitotic cells in the KO showed a shift toward a cortical hem fate. The cell counts of the other clusters remained relatively unchanged upon *PURA* KO (Figure 5B, C). Additionally, a slight increase in abundance of VLMCs (+3.5%) and dorsal progenitor cells (+5%) was seen (Figure 5C). The upregulation of VLMCs aligns with our findings in 2D NPC differentiations, where genes enriched in this cluster were similarly elevated, such as *PDGFRA* (Figure 2G, Figure S7A). Taken together, *PURA* KO organoid cells seemed to be trapped in a more proliferative, progenitor-like state compared to WT organoids.

To further investigate regional and cell type-specific differences, we analyzed key developmental markers. The telencephalic progenitor marker *PAX6* was uniformly expressed across cells, with enriched expression specifically in the *VSX*+ cell cluster under *PURA* KO conditions (Figure 5D). *FOXG1*, typically expressed throughout the telencephalon, was selectively restricted to earlier progenitor cells in KO organoids (Figure 5D), suggesting a potential dysregulation already in early progenitors. Furthermore, a higher abundance of *EMX1* expression indicated a more dorsal telencephalic identity in KO cells. General neuronal markers (*STMN2, MAP2*) showed high expression in both conditions without obvious changes. However, cells expressing the early GABAergic marker *GSX2* were reduced, not only in the GABAergic cluster but also in radial glial progenitors, potentially contributing to the reduction in radial glial cells. Later-stage GABAergic markers *DLX6-AS1* and *GAD2* were also decreased, whereas the glutamatergic marker *SLC17A6* was enriched in *PURA* KO organoids, further reinforcing the shift toward an excitatory neuronal fate (Figure 5D).

### Cell-type changes driven by cell fate shift in *PURA* KO organoids

To better grasp the initiation of the observed cell type maldistribution during the differentiation of *PURA* KO organoids, we performed a pseudotime analysis using Monocle3 [35]. This allowed us to trace the trajectories from undifferentiated progenitor cells to differentiated neuronal subtypes. As a result, differentiation pathways can be reconstructed and early timepoints of molecular differences upon perturbation be identified that are causative for changes of neuronal homeostasis. To simplify the approach, low-count and non-neuronal clusters (IPC2, oligodendrocytes, *VSX*+ cells, and VLMCs) were excluded and the combined dataset (WT and KO organoids) was used for the analysis. The analysis revealed early branching in radial glial progenitor cell state, leading either toward cortical hem/choroid plexus progenitors or to dividing radial glial cells, which progressed to neuronal clusters (black arrowhead, Figure 6A, upper panel). Pseudo-time analysis, starting from dividing radial glial cells, revealed distinct trajectory patterns between WT and KO samples, indicating altered cell fate determination in proliferating radial glial cells in *PURA* KO organoids (Figure S8E-G). This divergence affects the branching in favor of cortical hem precursors and other neural types, suggesting a cell fate switch occurring early in neural differentiation.

**Figure 6.**
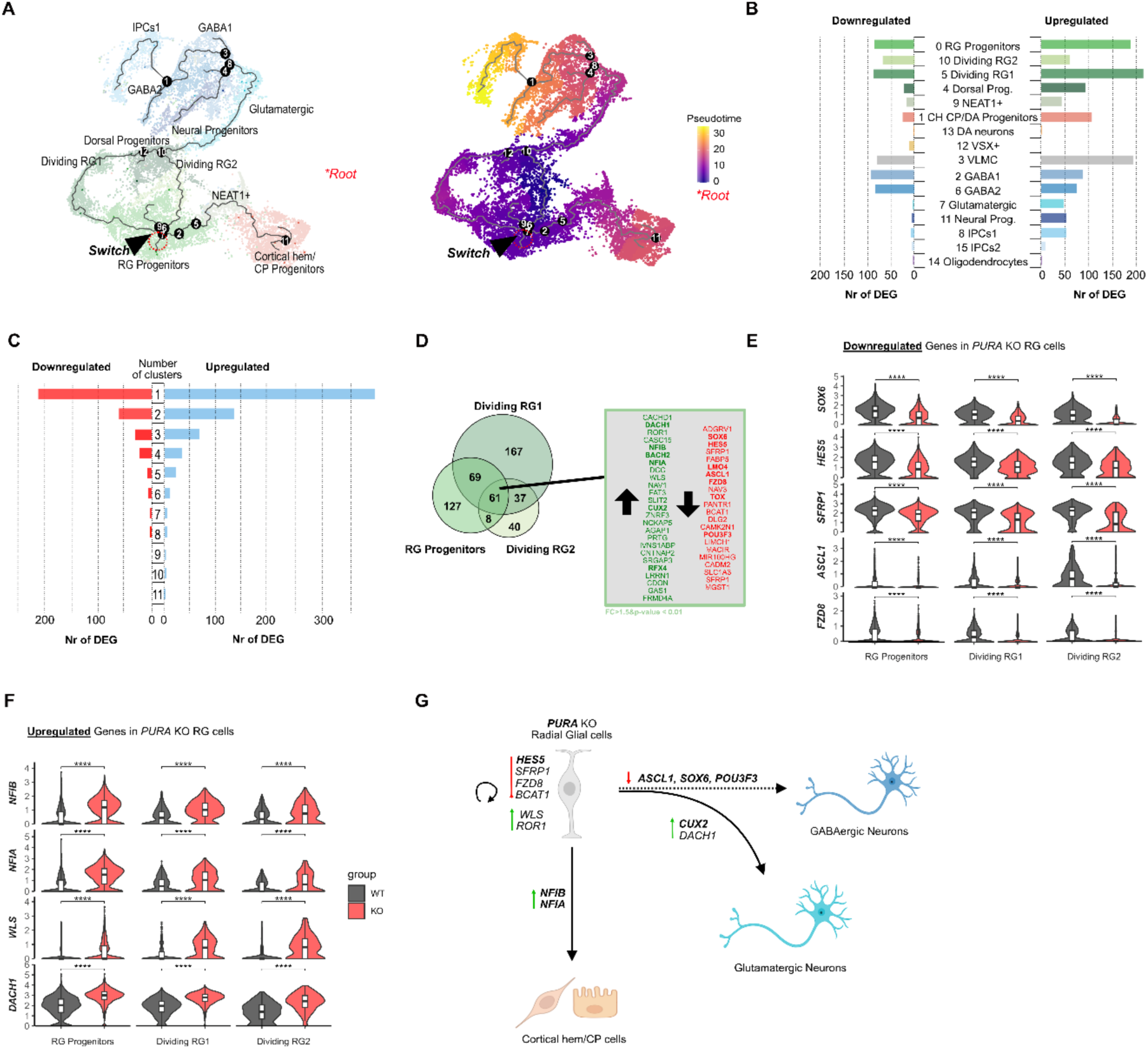
Maldistribution of cell types in *PURA* KO cerebral organoids due to changed trajectory. **(A)** Trajectory analysis (left) and pseudo-time analysis (right) using Monocle3. Numbers within the circles are provided for reference purposes only and do not imply any hierarchies in differentiation. The root of the pseudo-time trajectory is marked by a dotted red circle; the branching point is indicated by a black arrow. **(B)** Bar plot showing DEGs per cluster (log2(FC) > 1, q-value < 0.05). **(C)** Bar plot illustrating number of genes that are either uniquely de-regulated in a single cluster or shared across multiple clusters (up to 11); down = red, up = blue. **(D)** Chart showing overlap of differentially expressed genes in dividing radial glial (RG) cells and their non-dividing progenitors. 61 genes were commonly differentially expressed across all radial glial subtypes. **(E-F)** Violin plots of DEGs important for lineage commitment in RG progenitors, Dividing RG1 and RG2 cells. Downregulated factors are shown in (E), upregulated in (F). **(G)** Schematic overview of lineage switch happening in *PURA* KO cells leading to mis-differentiation due to the deregulation of crucial lineage drivers.

### Gene expression changes in radial glial cells upon *PURA* KO

To better understand the molecular changes underlying the maldistribution in cell types and the cell fate switch, a differential gene expression analysis was performed for each cell type/cluster of the cerebral organoids using the FindMarkers function in Seurat. Gene expression in most cell types was drastically changed upon *PURA* KO, with a total of 1,824 genes differentially expressed among all clusters (Supplementary Table S5). Already in early dividing and non-dividing radial glial cells, large changes in gene expression were seen, which are suited to explain the early fate-switch (Figure 6B). Among the 1,824 differentially expressed genes across all cell types, 989 were changed in only one cluster, while the rest were found in multiple clusters (Figure 6B, C). As our trajectory analysis suggested an early cell-fate switch during neural differentiation, we focused on differentially expressed genes in dividing and non-dividing radial glial progenitors (Figure 6D), where key transcriptional changes are already evident. 61 genes were commonly differentially expressed across all radial glial subtypes. Key regulators of progenitor maintenance and neurogenic competence, including *HES5, SFRP1, FZD8*, and *ASCL1*, were significantly reduced in KO progenitors across all clusters (Figure 6E), indicating a loss of progenitor identity and impaired neurogenic potential. Conversely, *NFIB, NFIA, WLS*, and *DACH1* were significantly upregulated (Figure 6F), suggesting a shift toward gliogenic and alternative differentiation pathways.

Based on these results, we constructed a schematic model of altered fate specification in PURA-deficient radial glial cells (Figure 6G). In the knockout condition, downregulation of *HES5, FZD8*, and *SFRP1* marks the destabilization of progenitor maintenance pathways, while reduced *ASCL1*, *SOX6*, and *POU3F3* expression likely impairs GABAergic neuron generation. Simultaneously, upregulation of *CUX2* and *DACH1* may bias progenitors toward a glutamatergic neuron fate, while elevated *NFIB* and *NFIA* levels indicate an increased commitment to glial or cortical hem/choroid plexus lineages. Notably, increased *WLS* and *ROR1* expression suggested altered WNT signaling dynamics contributing to these fate shifts. This is in line with observations in our 2D NPC experiments, where we observed a downregulation of genes associated with progenitor cell maintenance (Figure 2G, J). Given these similarities, NPCs might serve as a 2D-culture proxy for our radial glial progenitor cells in cerebral organoids (Figure S9).

In conclusion, our data reveal that PURA deficiency disrupts early transcriptional programs in radial glial progenitors, leading to impaired GABAergic differentiation, increased glutamatergic bias, and aberrant gliogenic or non-neuronal fate acquisition.

## Discussion

Our study provides a first comprehensive investigation into the role of PURA in human neurodevelopment through iPSC-derived 2D and 3D models. Using transcriptomics, an assessment of molecular markers in undifferentiated iPSCs confirmed that loss of PURA did not impair key pluripotency features. This aligns with the observation that PURA expression is low in iPSCs. Consistent with the increase of PURA expression upon neural differentiation, loss of PURA results in a downregulation of neural maintenance transcription factors (*SOX2, PAX6, SOX3, POU3F2*) and an upregulation of non-neuronal factors (*SOX9, TWIST1, PDGFRA*) in NPCs. This observation already suggested that PURA is critical for neural lineage commitment and maintaining the progenitor state.

To better understand the effects of observed changes in gene expression at very early stages of neural development, we investigated dynamically self-organizing 3D-brain structures in WT and *PURA* KO cerebral organoids. Morphological analyses of cerebral organoids revealed no gross differences in structure or size, which is consistent with mostly unremarkable brain morphology in PURA syndrome patients [5,8].

Albeit the inconspicuous morphology, our scRNA-seq analyses demonstrated abnormalities in cell type distribution in *PURA* depleted cerebral organoids (day 32). In mouse models, only decreased levels of the general neuronal marker MAP2 have been reported, suggesting reduced levels of mature neurons [20,21]. However, cell type specific responses to *PURA* loss were not reported so far. Our data now allow, for the first time, to describe the effects of PURA deficiency at the single cell level and thus at the cell type level. As a result, we were able to identify an imbalance between excitatory (glutamatergic) and inhibitory (GABAergic) neurons. Our findings indicate that PURA plays an important role in the differentiation of both GABAergic and glutamatergic neurons. In *PURA* KO cerebral organoids, GABAergic neuron clusters expressing *DLX2, GAD1,* and *GAD2* were significantly reduced, suggesting impaired maturation of those cells. This is consistent with previous studies highlighting the role of DLX transcription factors in GABAergic neuron development and migration [70]. More broadly, the forebrain marker *FOXG1* and its associated long non-coding RNA *LINC01551* was downregulated across multiple cell clusters in the *PURA* KO condition, indicating disrupted forebrain lineage specification and neuronal identity (Figure S10A, B). Additionally, we observed an overproduction of glutamatergic neurons in *PURA* KO organoids, evident from the enrichment of *FEZF2* and *OTX2*, which drive excitatory neuronal fate [71–73]. This shift towards an excitatory phenotype exacerbates the E/I imbalance. Furthermore, electrophysiological assessment of 2D differentiated neurons from NPCs showed significantly higher spike and burst rates in *PURA* KO neurons compared to WT, indicating neuronal hyperactivity upon loss of *PURA*. This shows that the neuronal cultures gain functional hyperexcitability upon loss of PURA and supports the notion of E/I imbalance beyond marker expression analysis.

An impairment of the homeostasis of GABAergic/glutamatergic neurons has previously been reported in NDDs such as Fragile-X syndrome and Rett syndrome, suggesting a common, epilepsy-related disease mechanism [74–77]. In this context, the excitatory-inhibitory imbalance observed in *PURA* KO organoids is of particular interest, given that epilepsy is a frequent clinical feature of PURA syndrome [78].

Furthermore, *PURA* KO cerebral organoids also displayed an increased abundance of choroid plexus (CP) and cortical hem progenitors, suggesting a shift in neural lineage specification. Markers of CP cells, such as *TTR* and *RSPO2*, were significantly enriched, alongside WNT-signaling regulators (*ROR1*, *WLS*), which are essential for CP development. Additionally, dopaminergic progenitor markers *LMX1A* and *LMX1B*, typically associated with cortical hem identity, were upregulated, suggesting a bias toward alternative forebrain progenitor fates [66,79].

Importantly, we could now trace these cell type maldistributions back to transcriptional changes in RG progenitors. Differential gene expression analysis in dividing and non-dividing radial glial cells revealed early disruption of key neurogenic programs and transcription factors. Downregulation of progenitor maintenance and neurogenic regulators such as *HES5, ASCL1, SFRP1*, and *FZD8* points to a loss of neurogenic competence, particularly for GABAergic lineages. Simultaneously, upregulation of *NFIB, NFIA*, and *WLS* suggests a shift toward gliogenic or non-neuronal fates, including cortical hem and choroid plexus progenitors. These early fate changes in radial glial cells provide a mechanistic basis for the downstream maldistribution of differentiated neuronal and non-neuronal cell types observed in *PURA* KO organoids. In addition to altered cell fate decisions, these changes may also impact regional specifications.

Of note, *PURA* KO organoids retained high expression of proliferative markers (*TOP2A, MKI67, SOX2-OT*), indicating a more immature state. The increased presence of CP-like and cortical hem-like cells suggests that PURA is necessary for proper neural lineage specification, and its loss leads to aberrant forebrain development, potentially contributing to neurodevelopmental impairments associated with PURA syndrome. These findings mirror clinical features of PURA syndrome, including developmental delays and epilepsy [8].

One key function of PURA is the interaction with mRNAs in the cytosol. By comparing the dysregulated genes upon *PURA* deletion from both NPCs and cerebral organoids with a published PURA iCLIP dataset from HeLa cells [10], we identified a subset of transcripts that are potentially directly regulated by PURA. Thus, PURA might modulate neural and neuronal differentiation at least in part by interacting with specific RNAs. Although comparing highly divergent cell types, the analysis revealed that over 25% of the altered RNAs in the organoid dataset were PURA-bound transcripts (Figure S11). Furthermore, by overlaying differentially expressed genes from NPCs and organoids, we found that approximately 30% (n=87) of these genes in NPCs were also differentially expressed in cerebral organoids, reinforcing PURA’s broad post-transcriptional regulatory role in early neurodevelopment processes. Among these transcripts, we identified key genes involved in neuronal cytoskeleton remodeling (*SRGAP1* and *KIF21A*) to be downregulated, whereas several other transcripts, including tyrosine-protein kinase receptors *ROR1* and *ROR2*, as well as transcriptional regulators *NFIB* and *ERG*, were upregulated. Of note, the transcription factor NFIB was reported to be important for gliogenesis and astrocyte differentiation [80,81], suggesting that PURA directly modulates lineage commitment through this factor. Although PURA might also regulate gene expression by other, not-yet studied means, modulation of the stability of specific RNAs appears to be a likely way to affect lineage commitment of progenitor cells, resulting in changes in cell type maturation.

Previous organoid studies on NDDs such as Fragile X, Rett, Angelman, and Prader-Willi syndrome made great progress in identifying mainly proliferative and morphological differences in brain structures [5,8,51]. In organoids lacking PURA, no such obvious abnormalities were observed, setting *PURA* KO organoids apart from the previously studied NDD models. Furthermore, our scRNA-seq data allowed for pseudo-time and trajectory analyses, pinpointing the exact developmental stage where differentiation deviates. Such insights are crucial for understanding NDDs such as PURA syndrome, where less obvious morphological abnormalities result in neuronal malfunctioning. We are confident that our approach, leveraging an advanced set of early-to-late cell type marker genes (Figures 4E–F, S6, S7A, C), can be broadly applied to other NDDs to identify impairment of cellular homeostasis. This strategy facilitates the identification of very early cellular events that may contribute to disease-relevant processes. Unlike prior studies [82], the use of cerebral organoids at day 32 allowed us to identify multiple progenitor cell types at early developmental stages, as well as the emergence of later-developing cell populations. Together, these findings establish a valuable platform for studying the initial mechanisms underlying early NDDs.

Unexpectedly, we already uncovered hallmarks of this mis-differentiation in the marker analysis of 2D NPC cultures. This indicates that iPSC-derived 2D cultures might already be suitable for testing therapeutic strategies instead of having to rely on organoids or animal models, saving valuable time and resources. Together with the results of the trajectory analysis of the 3D organoids, it also suggests a very early onset of mis-differentiation in the absence of PURA. This was further confirmed by the failed progenitor cell maintenance, alterations in transcription factor networks leading to fate decision changes, and an impaired production of GABAergic neurons, resulting in an imbalance of excitatory and inhibitory neurons upon *PURA* KO. Together, these observations suggest an early onset of PURA-dependent cellular pathologies during early prenatal brain development, potentially already within a developmental window corresponding to the end of the first trimester of pregnancy (Figure S12A, B) [83,84]. This is consistent with reported increasing expression of PURA during early development [83]. However, as patients carry heterozygous *PURA* mutations, it remains to be determined to what extent the phenotypes observed in our homozygous KO model reflect the nature and severity of developmental alterations in patients. Complete loss of PURA may result in stronger or additional developmental phenotypes than the heterozygous state present in patients. However, if related developmental defects also occur in patients, this may have important implications for therapeutic strategies, as interventions initiated after birth might not be able to prevent early neural mis-differentiation.

## Additional Information

### Ethics approval and consent to participate

The original human iPSC line (HMGU12(ISFi002-A) was generated by Dr. Magdalena Götz from the LMU Munich and received approval for the use in research by the LMU Ethics Commission (approval nr.: 21-0552KB).

### Availability of data and materials

Sequencing data will be made publicly available upon publication. Uncropped images of Western blots are shown in Figure S13.

### Authors’ contributions

SB and AD performed and analyzed scRNAseq data, SM, CK, SB, AO and LM performed biochemical assays, cloning, and immunofluorescence stainings, SB, CK, SM and ER handled iPSCs and NPCs. SM performed and analyzed MEA experiments, JF and ME supported and supervised MEA studies. SB and CK differentiated and analyzed organoids, SR and SK performed high-throughput sequencing. KZ evaluated data. SB, SM, CK, AD and DN conceptualized the project, designed experiments, and wrote the manuscript. All authors reviewed the manuscript.

## Acknowledgements

We are grateful to Magdalena Götz for her helpful advice and support. We thank Helmut Blum for his constant support. We also like to thank Melina Klostermann and members of the Dueck and Niessing labs for proofreading and fruitful discussions.

