## Supplementary Figures S1-S13 for "Loss of PURA alters neural cell fate decisions and impairs neuronal homeostasis"

anne.dueck@tum.de

dierk.niessing@uni-ulm.de

### Content:



- *Supplementary Figure S1 – Validation of* PURA *KO in induced pluripotent stem cell (iPSC) Line*
- *Supplementary Figure S2 – Karyotyping of WT and* PURA *KO iPSC lines and off-target analysis*
- *Supplementary Figure S3 – Validation of WT and* PURA *KO NPC differentiation*
- *Supplementary Figure S4 – FACS sorting of single-cell organoid suspension*
- *Supplementary Figure S5 – Quality control and processing scRNA-seq data*
- *Supplementary Figure S6 – Heatmap of top 10 enriched genes per cell type of combined dataset resolution 0.4*
- *Supplementary Figure S7 – Cell-type identification using an extended set of canonical marker genes*
- *Supplementary Figure S8 – Cell cycle analysis, trajectory and pseudotime analysis of WT and* PURA *KO cerebral organoids*
- *Supplementary Figure S9 – Trajectory and pseudotime analysis of WT and KO cerebral organoids*
- *Supplementary Figure S10 – Differential gene expression (DEG) analysis of cerebral organoid clusters.*
- *Supplementary Figure S11 – Differentially expressed, PURA-bound genes in cerebral organoids and NPCs*
- *Supplementary Figure S12 – Gene expression analysis of early human embryogenesis and cerebral organoids*
- *Supplementary Figure S13 – Uncropped Western Blots*

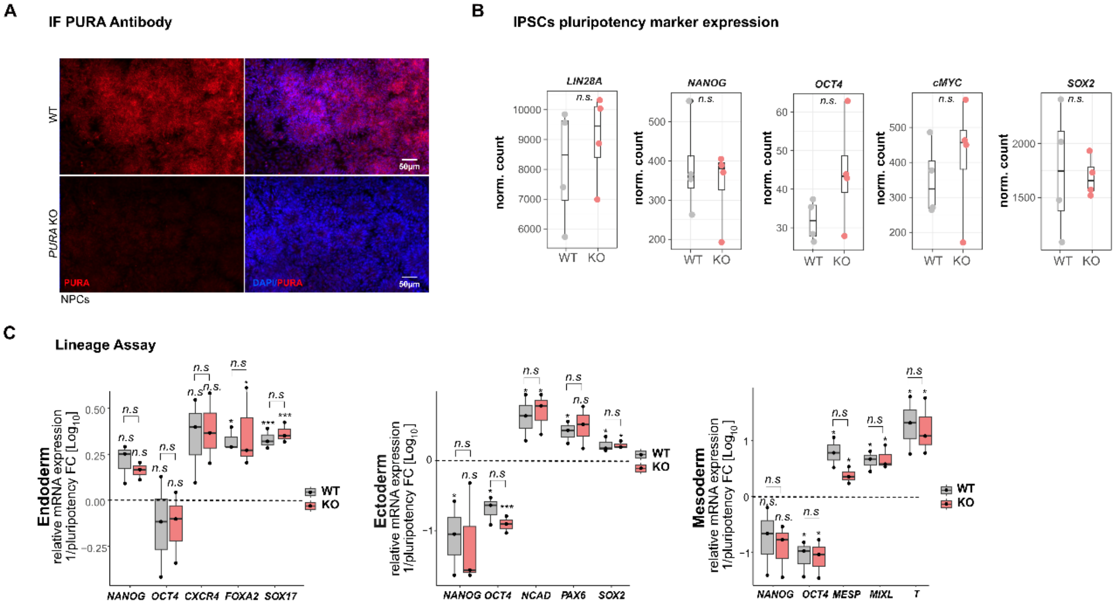


**Supplementary Figure S1 – Validation of *PURA* KO in induced pluripotent stem cell (iPSC) Line. (A)** Immunofluorescence staining of wild-type (WT) neural progenitor cells (NPCs) and *PURA* knock-out (KO) NPCs using anti-PURA antibody (red) and DAPI (blue). Scale bar: 50 µm. **(B)** Validation of pluripotency in WT and *PURA* KO iPSC lines, showing normalized RNA counts measured in RNA Sequencing of pluripotency markers *LIN28A*, *NANOG*, *OCT4*, *c-MYC*, and *SOX2*, with no significant differences between cell lines. Differences between KO and WT were assessed with the DESeq2 Wald test and Benjamini-Hochberg adjustment. **(C)** Real-time qPCR analysis following lineage differentiation assay into ectoderm (left), endoderm (middle), and mesoderm (right) of WT and *PURA* KO iPSCs, demonstrating no significant differences between WT and KO cell line but confirming successful differentiation into all three lineages. Lineage cells *vs* iPSC state p values were generated with two-sided one-sample t-test. WT *vs* KO p values were generated with unpaired two-sided Welch’s t-test (n = 3 independent differentiation). * = p-value < 0.05, ** = p-value < 0.01, *** = p-value < 0.001.

**A**

**Karyogram iPSCs *wild-type***

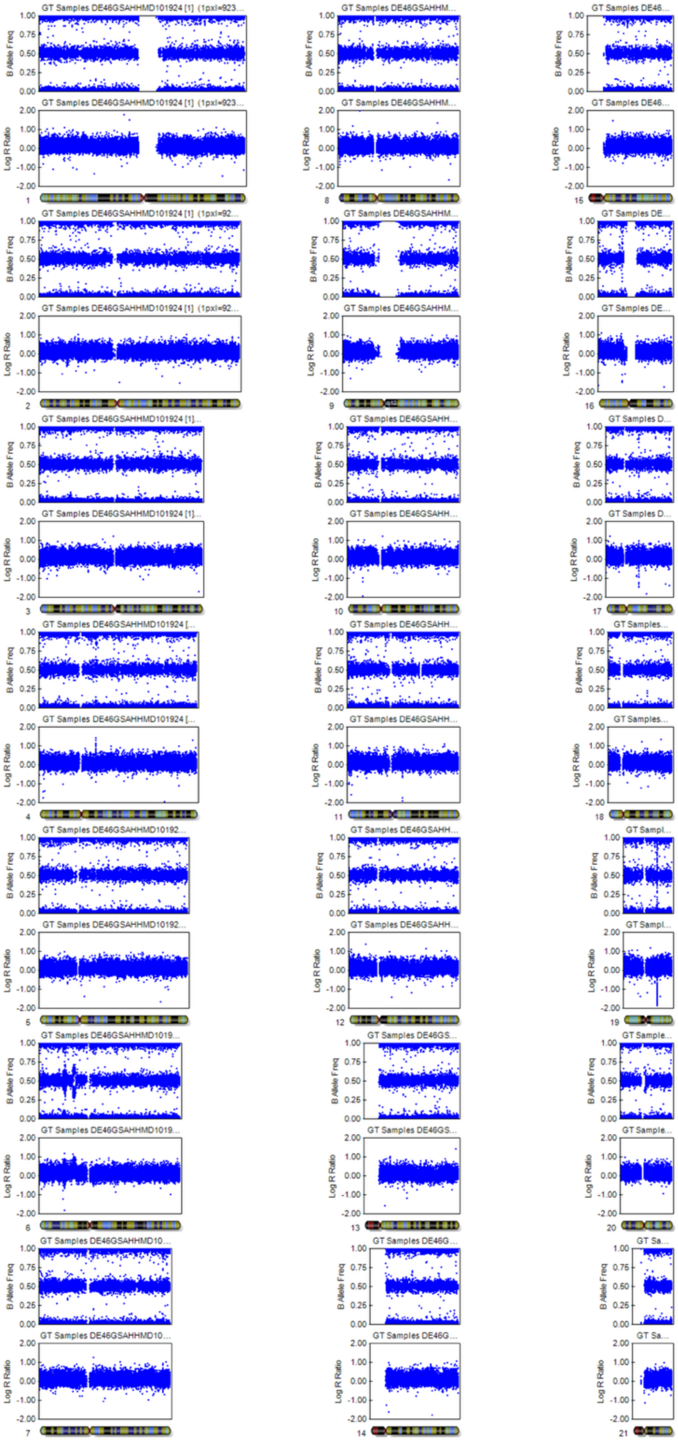


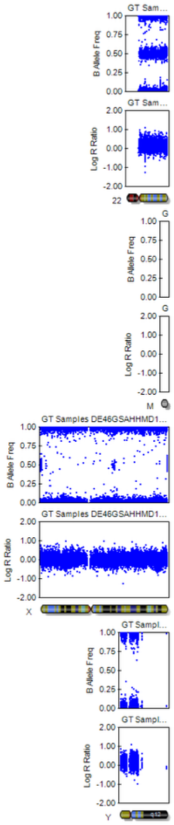


**B**

**Karyogram iPSCs *knockout Clone20***

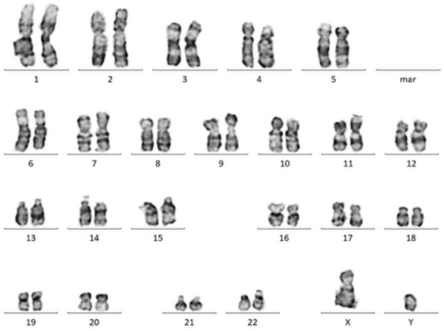


**C**

| Gene | Chr | Sequence | Mismatches | Score |
| --- | --- | --- | --- | --- |
| FAM43A | 3 | 5'-GGCGTGGCAGCGCAGCATCACGG-3' | 4 | 0.83 |
| STRIP1 | 1 | 5'-GGCTGAGAAGCGCAGCATCCTGG-3' | 4 | 0.49 |
| LAMB3 | 1 | 5'-GTCCGCTGAGCGCAGCATGATGG-3' | 4 | 0.43 |
| DNAH1 | 3 | 5'-GGAGGTGGAGCGCAGCATGAAGG-3' | 4 | 0.36 |
| On-target sequence | | **5'-GGCAGCGGAGCGCAGCATCATGG-3'** | Score | **15** |

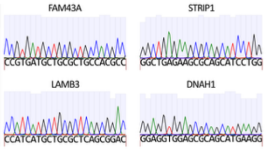


| Gene | Chr | Sequence | Mismatches | Score |
| --- | --- | --- | --- | --- |
| PURB | 7 | 5'-GCGAAGCTCATAGACGACTACGG-3' | 2 | 3.91 |
| C8A | 1 | 5'-GCCAAGTTCATCAATGACTATGG-3' | 3 | 0.20 |
| SON | 21 | 5'-GCCAAGCACATCAACAACAATGG-3' | 4 | 0.04 |
| MINDY3 | 10 | 5'-GCCAAGCTCTTCGACAGCCAAGG-3' | 4 | 0.03 |
| On-target sequence | | 5'-GCCAAGCTCATCGACGACTACGG-3' | Score | **52** |

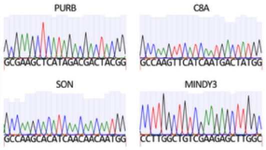

**Supplementary Figure S2 – Karyotyping of WT and PURA KO iPSC lines and off-target analysis.** Karyogram of HMGU12 iPSC WT line **(A)** and after PURA KO in iPSCs Clone20 **(B)**. **(C)** Table of potential off targets sequences for upstream and downstream guide RNAs. Sanger sequencing confirmed the absence of unintended mutations at the analyzed sites.

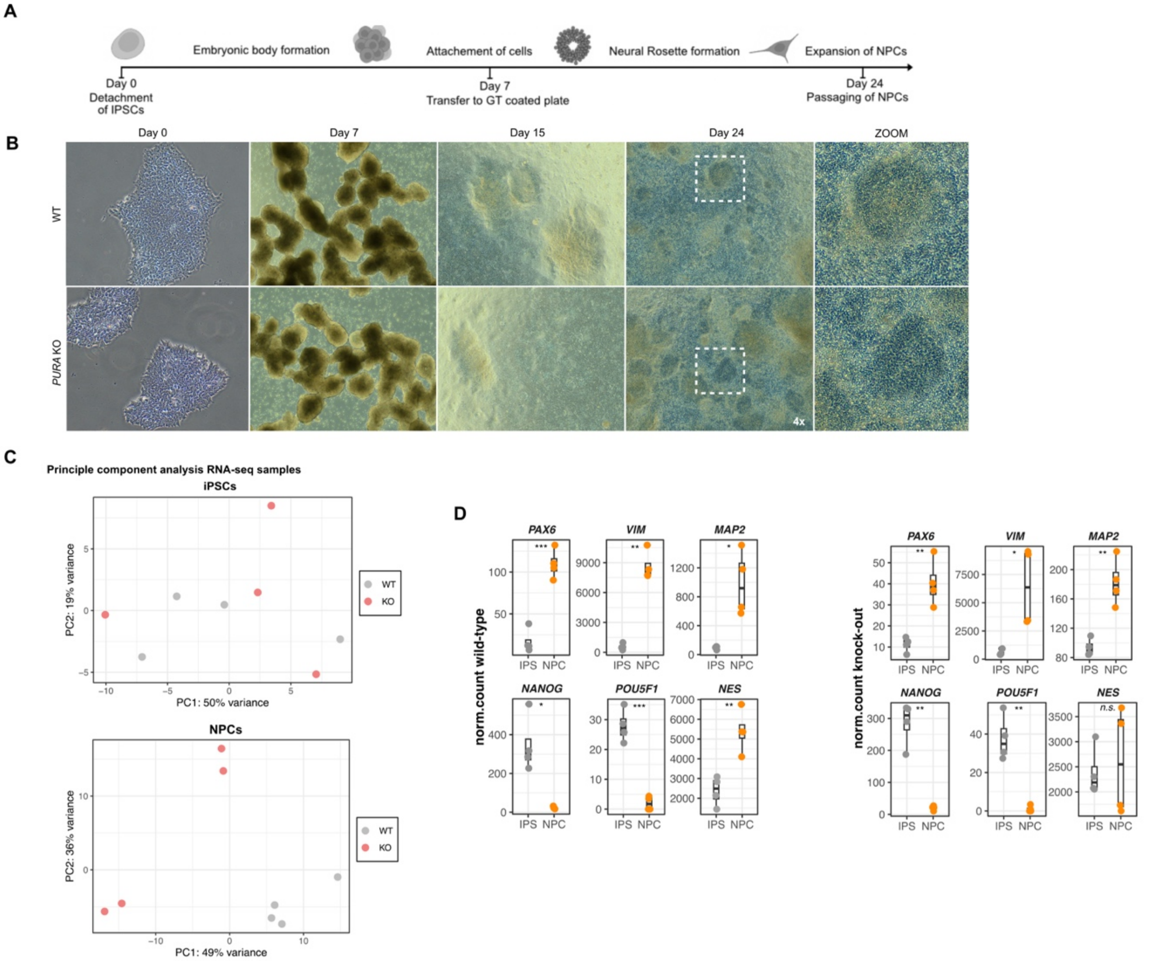


**Supplementary Figure S3 – Validation of WT and *PURA* KO NPC Differentiation.** **(A)** Schematic drawing of differentiation protocol. **(B)** Bright-field images of NPC differentiation from WT and *PURA* KO iPSCs at different time points (images below). Cells were initially grown as embryoid bodies (Day 0, 7) and subsequently replated (Day 15, 24), where neural rosettes emerged. **(C)** Principal Component Analysis (PCA) of WT (grey) and KO (coral) NPC samples (n=4), illustrating transcriptomic differences between conditions. **(D)** Validation of differentiation of WT and *PURA* KO NPCs by qPCR, comparing normalized RNA expression levels in iPSCs and NPCs. NPC markers (*PAX6*, *VIM*, *MAP2*) are significantly enriched, while iPSC markers (*NANOG*, *POU5F1*, *NES*) are reduced, confirming successful differentiation. P values were generated with unpaired two-sided Welch’s t-test. * = p-value < 0.05, ** = p-value < 0.01, *** = p-value < 0.001.

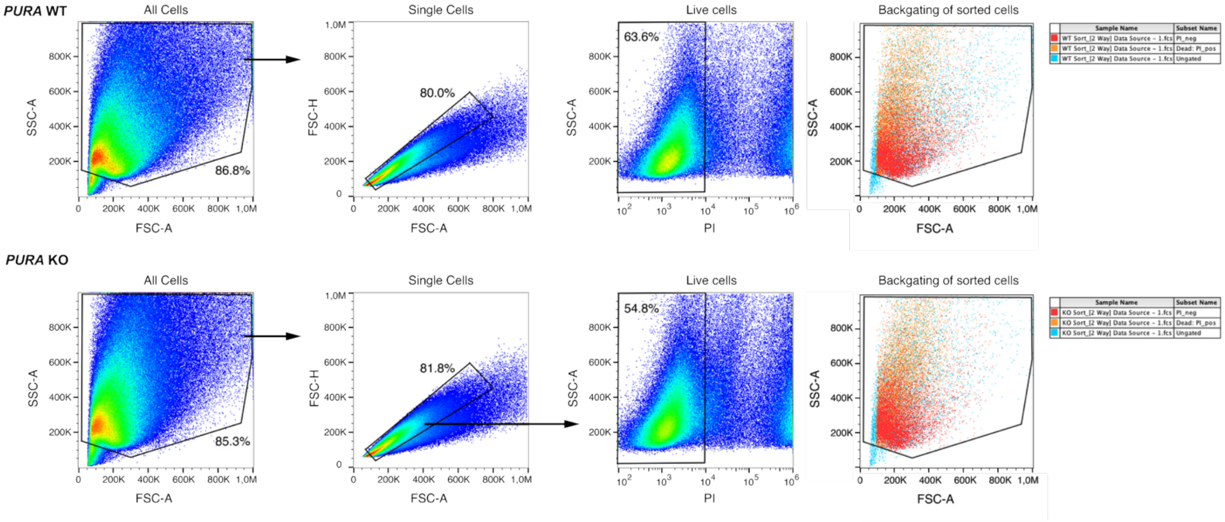


**Supplementary Figure S4 – FACS sorting of single-cell organoid suspension. (A-B)** FACS sorting of cell-suspensions derived from (A) WT and (B) *PURA* KO cerebral organoids, stained with propidium iodide (PI), gated first for cells, single cells and then living cells. Backgating of sorted cells shows equal distribution of sorted cells. Sorted cells were used for scRNA-seq experiments.

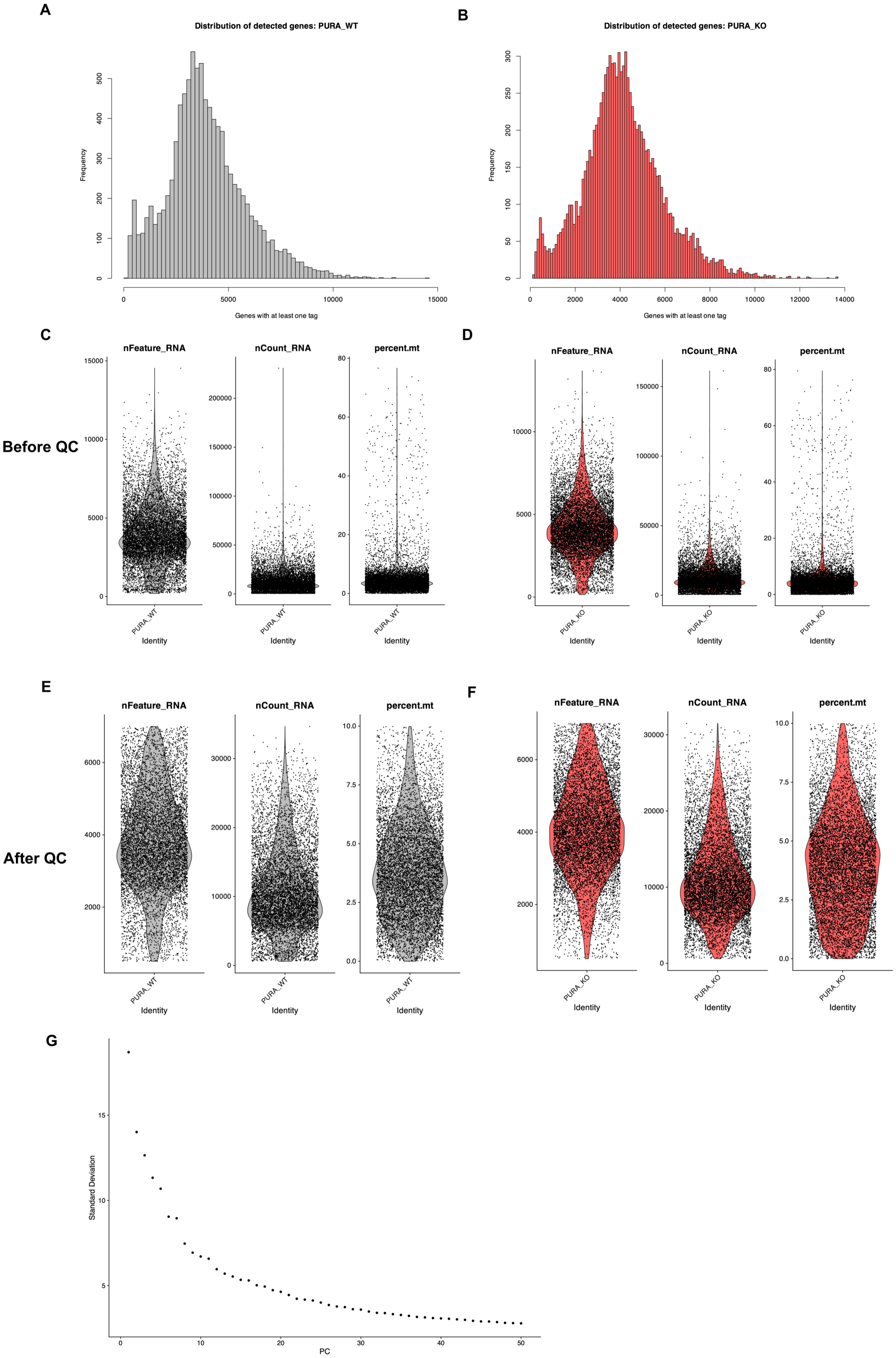



**Supplementary Figure S5 – Quality control and processing scRNA-seq data. (A)** Distribution of detected gene for the *PURA* WT data set, **(B)** distribution of detected gene for the *PURA* KO data set. **(C)** Violin plots showing the unique number of genes detected per cell (“nFeature_RNA”), total number of UMIs (RNA molecules) detected per cell (“nCount_RNA”) and percentage of mitochondrial gene content per cell (“percent.mt”) before and after QC for *PURA* WT **(D)** Same categories as (E) but plotted for the *PURA* KO data set. **(G)** Elbow Plot with principal components for the integrated data set of WT and PURA organoids.

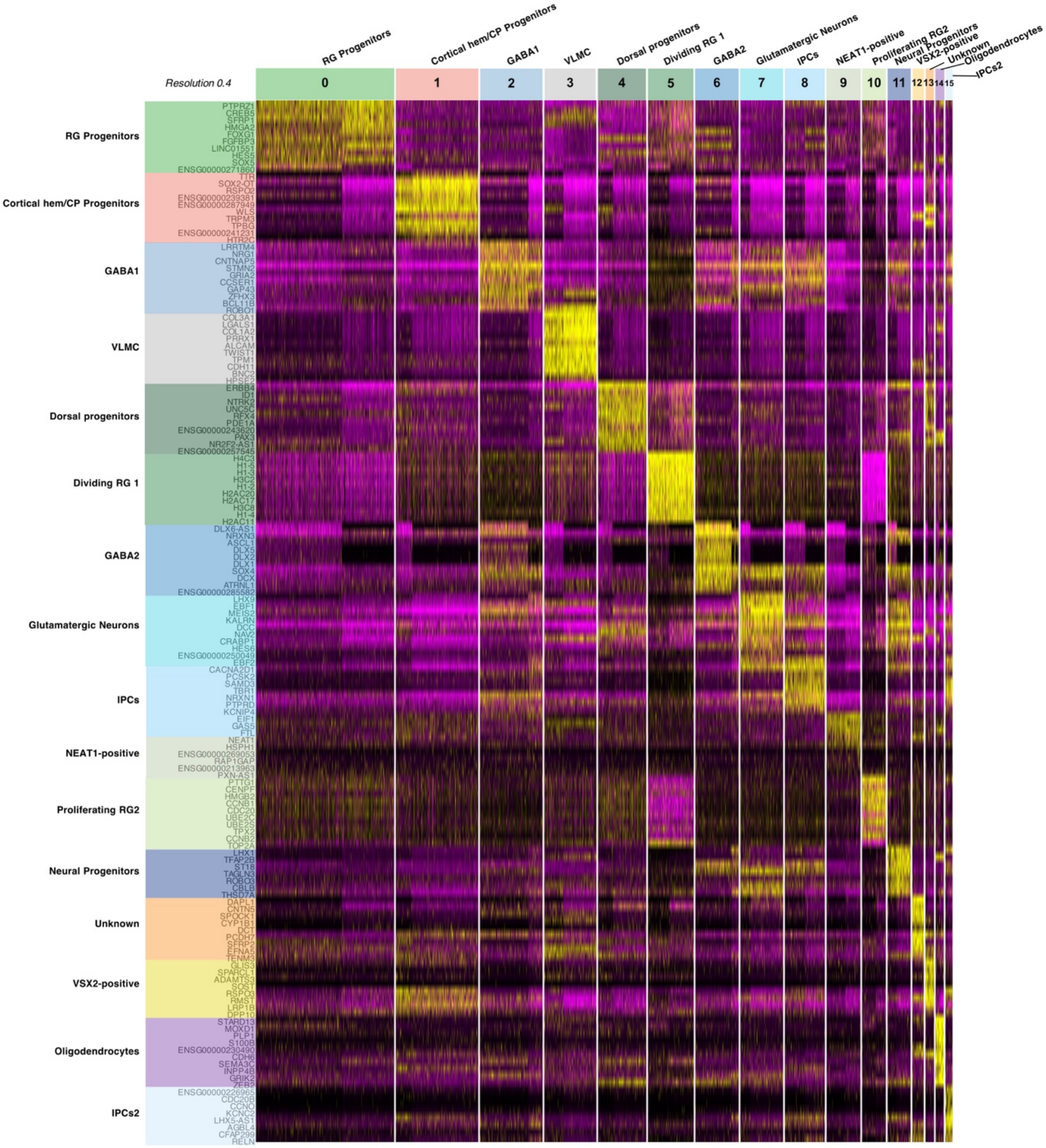


**Supplementary Figure S6 – Heatmap of top 10 enriched genes per cell type of combined dataset resolution 0.4**. Seurat’s FindAllMarker function was used to compute the top10 genes identifying positive marker genes per cluster.

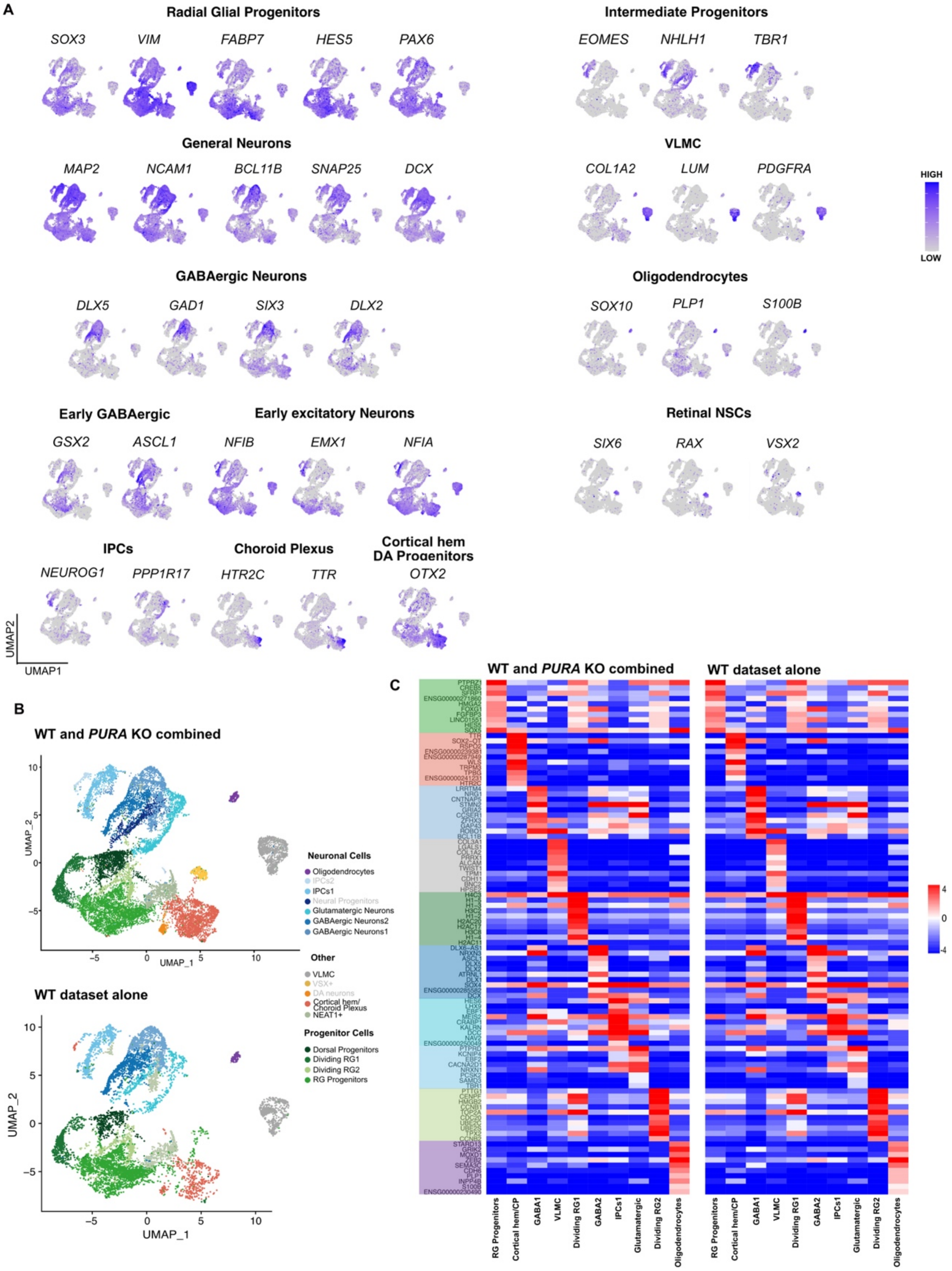


**Supplementary Figure S7 – Cell-type identification using an extended set of canonical marker genes. (A)** Radial glial cells were identified by expression of *SOX3*, *VIM*, *FABP7*, *HES5*, and *PAX6*. General neuronal markers included *MAP2*, *NCAM1*, *BCL11B*, *SNAP25*, and *DCX*. GABAergic neurons were marked by *DLX5*, *GAD1*, *SIX3*, and *DLX2*, with early GABAergic populations expressing *DLX5* and *ASCL1*. Markers for early excitatory neurons included *NFIB*, *EMX1*, and *NFIA*. Intermediate progenitor cells (IPCs) were identified by expression of *NEUROG1*

and *PPP1R17*. Choroid plexus cells were marked by *HTR2C* and *TTR*, and *OTX2* was used to identify cortical hem and choroid plexus regions. Additional intermediate progenitor markers included *EOMES*, *NHLH1*, and *TBR1*. Vascular leptomeningeal cells (VLMCs) were marked by *COL1A2* and *LUM*. Oligodendrocyte lineage cells expressed *SOX10*, *PLP1*, and *S100B*. Retinal neural stem cells were identified by expression of *SIX6*, *RAX*, and *VSX2*. **(B)** UMAP visualization of single-cell RNA-seq data comparing WT and PURA KO conditions (top) and WT alone (bottom). The combined WT and PURA KO dataset (Resolution 0.4, upper panel) reveals 16 distinct cell types, while the WT-only dataset (Resolution 0.2, lower panel) identifies 12 comparable cell types. **(C)** Corresponding heatmap showing expression of the top 10 marker genes per cluster in the combined dataset and in the WT-only dataset confirms that key marker gene profiles are largely preserved. This supports the robustness of cell type identification in the integrated dataset and validates the use of the combined analysis for downstream interpretation.

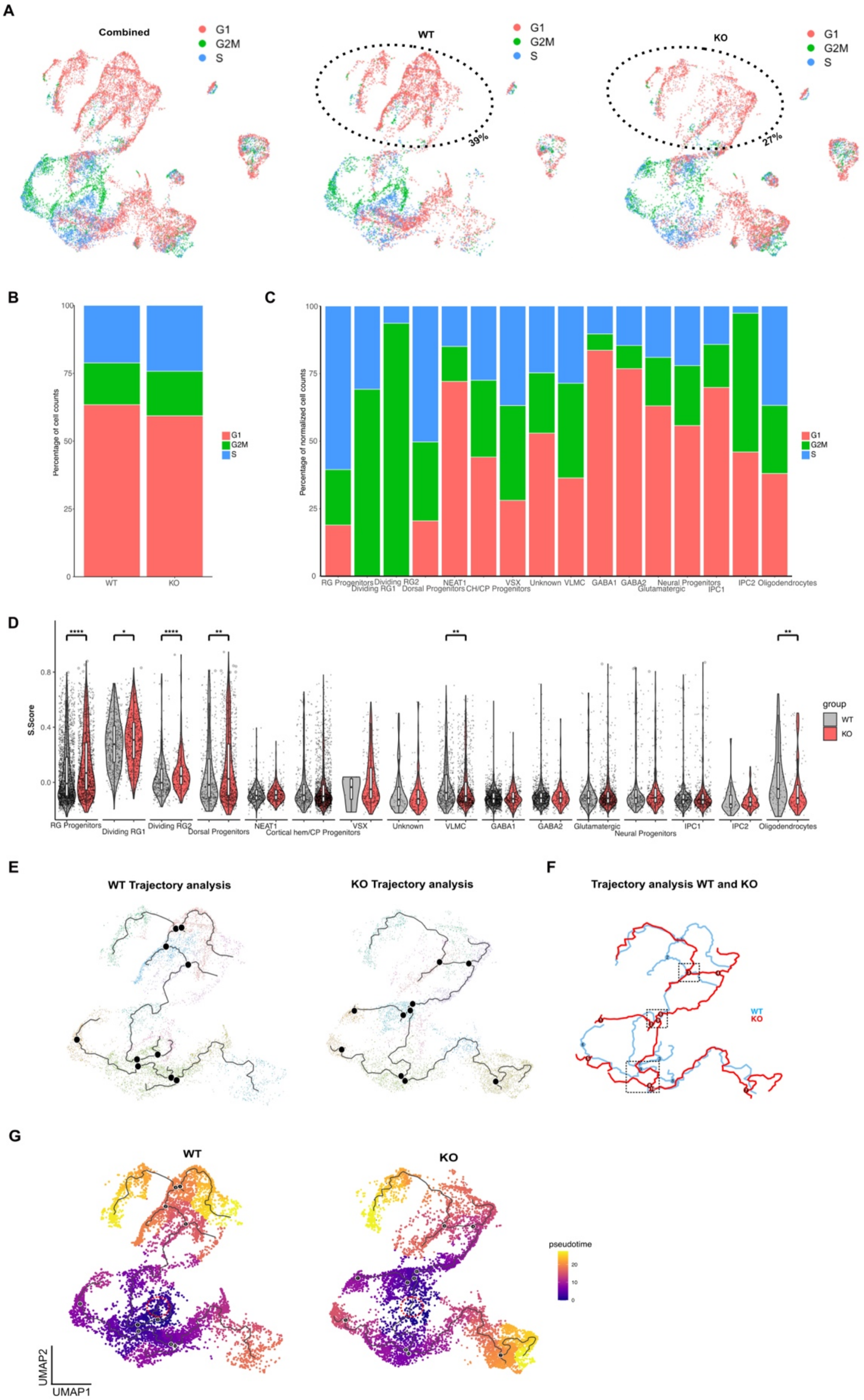


**Supplementary Figure S8 – Cell cycle analysis, trajectory and pseudotime analysis of WT and *PURA* KO cerebral organoids. (A)** The cell cycle of the combined dataset (left) WT dataset (middle) and KO dataset (right). **(B-C)** Bar plots showing the percentage of cells in each cell cycle phase (G1, S, G2/M) for WT and PURA KO conditions (B). Bar plots showing cell cycle phase distribution within each cell type in the combined dataset (C). **(D)** Violin plots comparing S-phase scores between WT and PURA KO cells across different cell types. Significant differences are observed in radial glial progenitors (RG), dividing RG progenitor subtypes 1 and 2, dorsal progenitors, and oligodendrocytes, indicating altered proliferative dynamics in PURA KO organoids. **(E)** UMAP Trajectory path over cell types of WT (left) and KO (right) cerebral organoids. **(F)** Overlay of WT (blue) and KO (red) trajectories revealing considerable differences. **(G)** UMAP of pseudo-time analysis of WT (left) and KO (right) data. As a starting point, a trajectory-arm in cluster 10 was used, which is indicated by a red dotted circle.

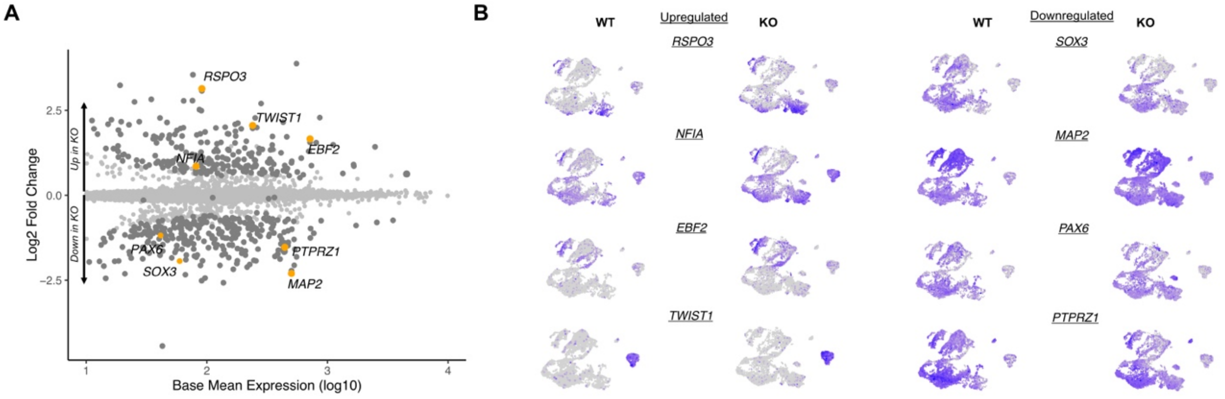


**Supplementary Figure S9 – Comparison of 2D and 3D dataset changes (A)** Bland–Altman plot comparing gene expression changes in the 2D NPC dataset, highlighting in orange the genes that are differentially expressed in NPCs and later observed in the 3D cerebral organoid dataset. **(B)** UMAP plot of the 3D cerebral organoid dataset showing the expression of these highlighted genes across relevant cell types. The overlap in gene expression changes between 2D NPCs and 3D organoids supports the use of NPCs as a reliable proxy to model early transcriptional changes observed in PURA-deficient neural development.

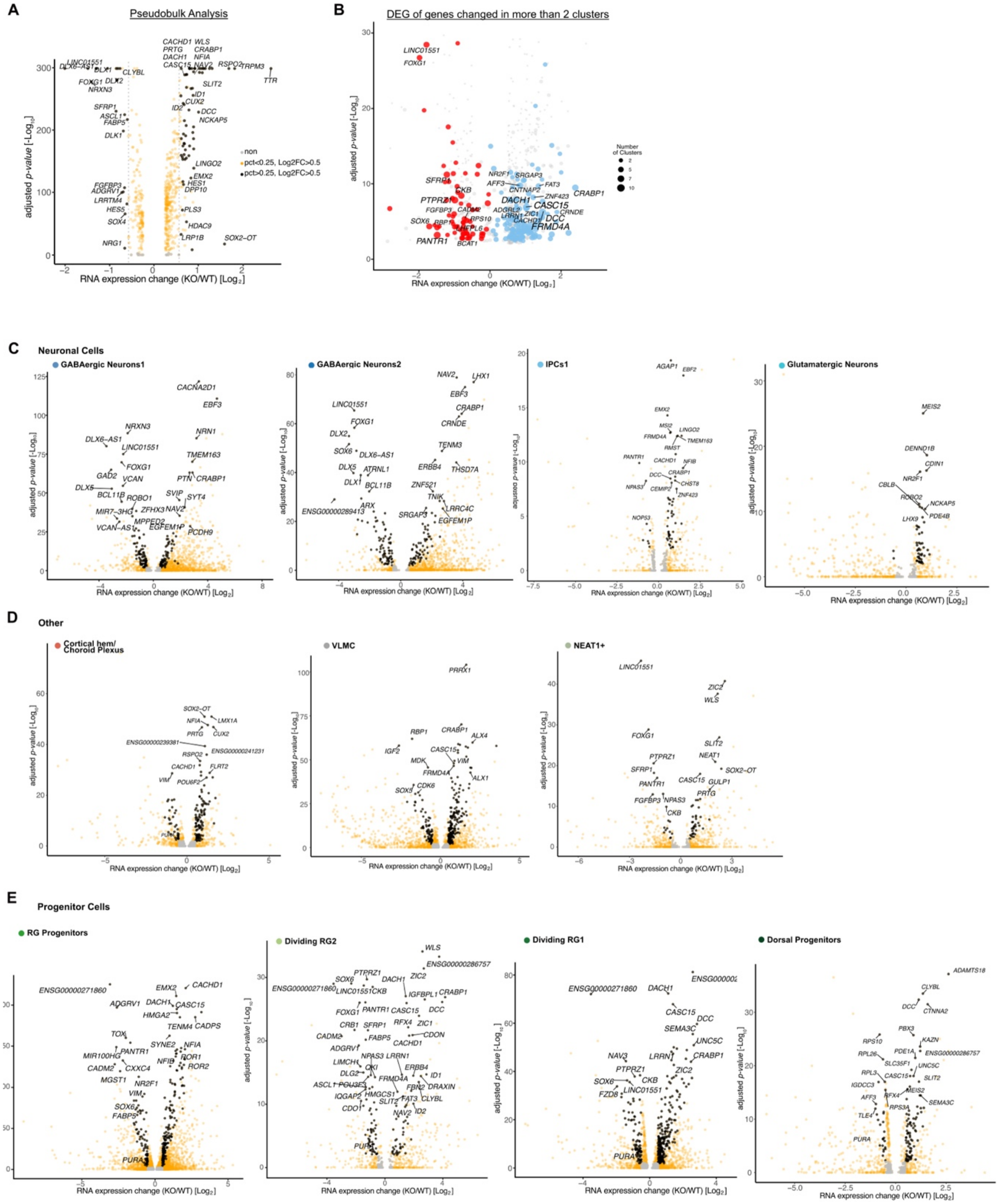


**Supplementary Figure S10 – Differential gene expression (DEG) analysis of cerebral organoid clusters. (A)** Volcano plot showing pseudo-bulk differential gene expression upon *PURA* KO. Genes in black are significantly differentially expressed; genes shown in orange were detected in fewer than 25% of cells (pct < 0.25) or had low expression changes ($\log_2$FC < 0.5). **(B)** Volcano plot displaying significant differentially expressed genes shared across more than two cell clusters. Genes differentially expressed in more than four clusters are labeled; dot sizes and font sizes reflect the number of clusters in which each gene is differentially expressed. **(C–E)** Cluster-specific differential expression analysis upon PURA KO: (C) Neuronal clusters including

GABAergic (GABA1, GABA2), glutamatergic neurons, and intermediate progenitor cells (IPCs). (D) Non-neuronal populations including cortical hem/choroid plexus (CP), vascular leptomeningeal cells (VLMCs), and NEAT1-positive cells. (E) Progenitor cell types including radial glial (RG) progenitors, dividing radial glia (divRG1 and divRG2), and dorsal progenitors.

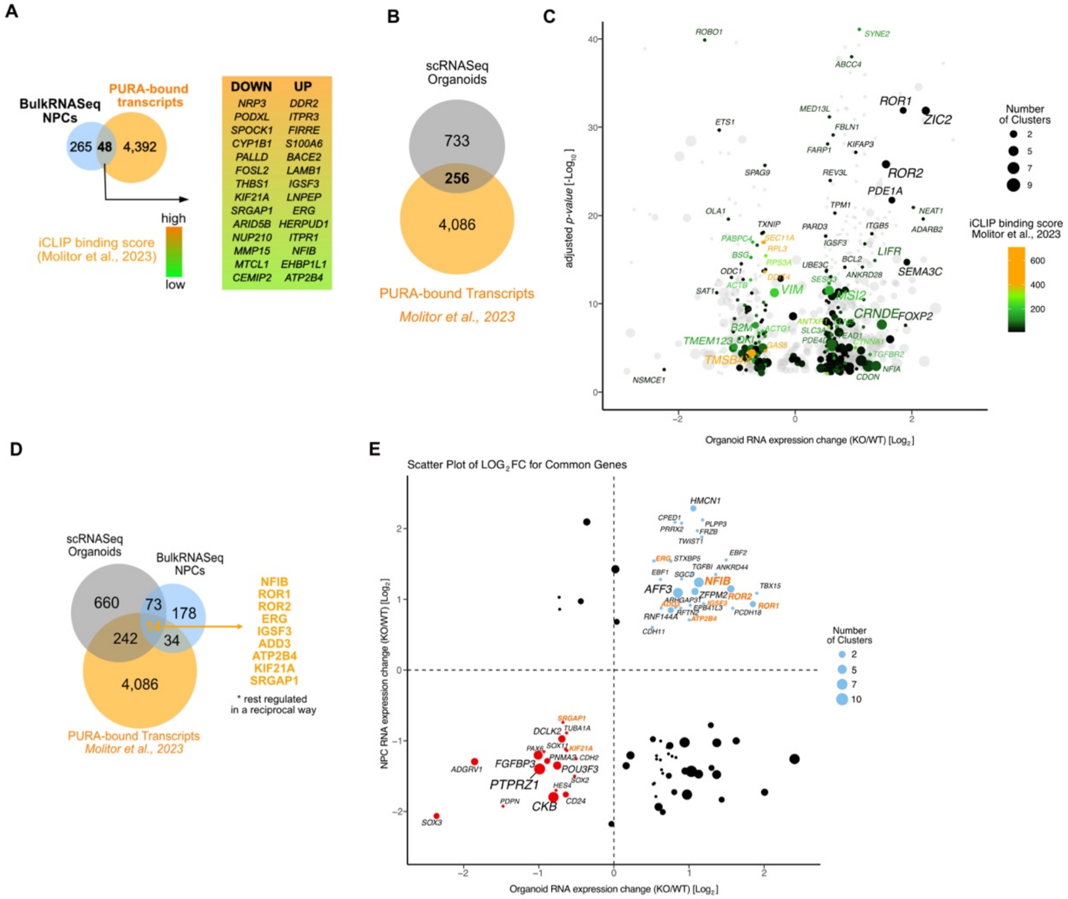


**Supplementary Figure S11 – Differentially expressed, PURA-bound genes in cerebral organoids and NPCs. (A)** Venn diagram showing overlap of earlier published iCLIP dataset with PURA bound transcripts (left) [1] and DEGs of NPC dataset (right). **(B)** Venn diagram showing overlap of earlier published iCLIP dataset with PURA bound transcripts in cerebral organoids. **(C)** Volcano plot of differentially expressed genes in *PURA* KO cerebral organoids that are bound by PURA [1]. The dot size depicts the number of clusters the transcripts is differentially expressed in (1-15). The color code depicts the detected iCLIP binding score. Orange genes have a high binding score, and green a low score [1]. **(D)** Venn Diagrams with numbers of genes that are differentially expressed in NPCs (bulk RNA sequencing; blue), in organoids (scRNAseq; grey) and bound by PURA in HeLa cells (iCLIP dataset; orange). **(E)** Scatter plot combining all three datasets. Blotted are the significantly differentially expressed genes appearing in the NPC and cerebral organoid datasets (87 genes). Genes are ordered according to their direction of regulation. The dot size depicts the number of clusters the RNA is differentially expressed in (1-15). The X- and Y-axis show the Log2 fold changes of differentially expressed genes in cerebral organoids and in NPCs, respectively. PURA-bound transcripts are labeled in orange.

**A**

| weeks | 5.0-6.0 | 6.6-7.5 | 8.0-9.2 | 9.5-11.5 | 12.0-14.0 |
| --- | --- | --- | --- | --- | --- |
| Radial glia | 4 donors<br>100,942 cells | 9 donors<br>271,786 cells | 7 donors<br>80,090 cells | 3 donors<br>29,623 cells | 3 donors<br>8,984 cells |
| Hem-associated cells (57-59) | 2 donors<br>201 cells | 6 donors<br>489 cells | 3 donors<br>272 cells | 2 donors<br>135 cells | 3 donors<br>391 cells |
| GABAergic neurons | 4 donors<br>28,349 cells | 9 donors<br>111,427 cells | 7 donors<br>87,316 cells | 3 donors<br>24,124 cells | 3 donors<br>33,579 cells |
| Glutamatergic neurons | 4 donors<br>27,229 cells | 9 donors<br>61,351 cells | 7 donors<br>52,056 cells | 3 donors<br>56,807 cells | 3 donors<br>20,883 cells |

**B**

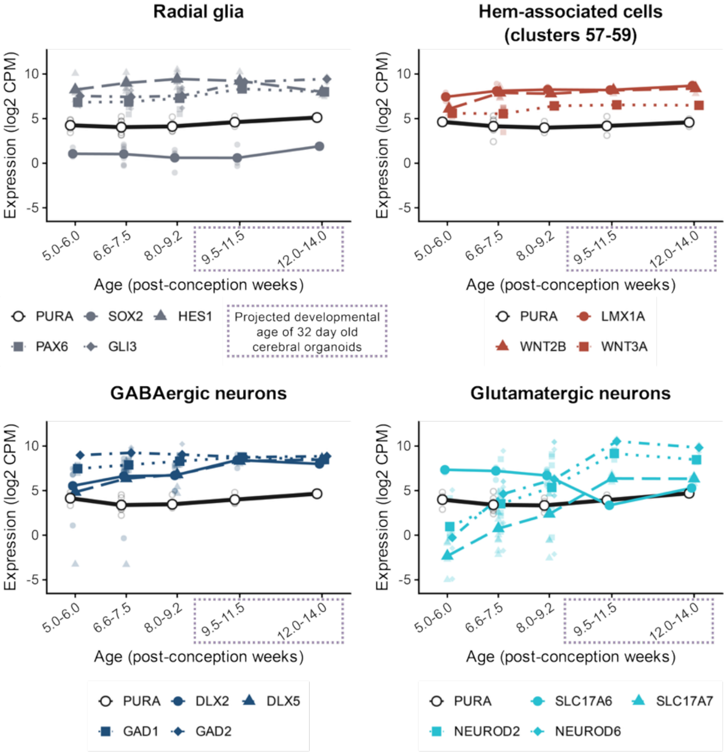



**Supplementary Figure S12 – Gene expression analysis of early human embryogenesis and cerebral organoids. (A)** Numbers of eligible donors and their cells in five post-conception age pools. Each donor contributed at least 20 cells; all displayed population-pool combinations included at least two eligible donors and 100 cells. Data were derived and reprocessed from reference [2]. **(B)** Individual-gene expression in radial glia and hem-associated clusters 57-59 (upper row), and GABAergic and glutamatergic neurons (lower row). Faint points represent donors; lines and larger symbols show equally weighted donor means of library-normalized log2-CPM. PURA is shown in charcoal with a thicker line. Small horizontal offsets separate genes within age pools and do not represent different ages. Lines connect cross-sectional age-pool means, not longitudinal measurements of individuals. Dotted purple line highlights the projected age of day 32 cerebral organoids with respect to human brain development which is 10-12 weeks +/-2.9 weeks. Assessment was done based on reference [3].

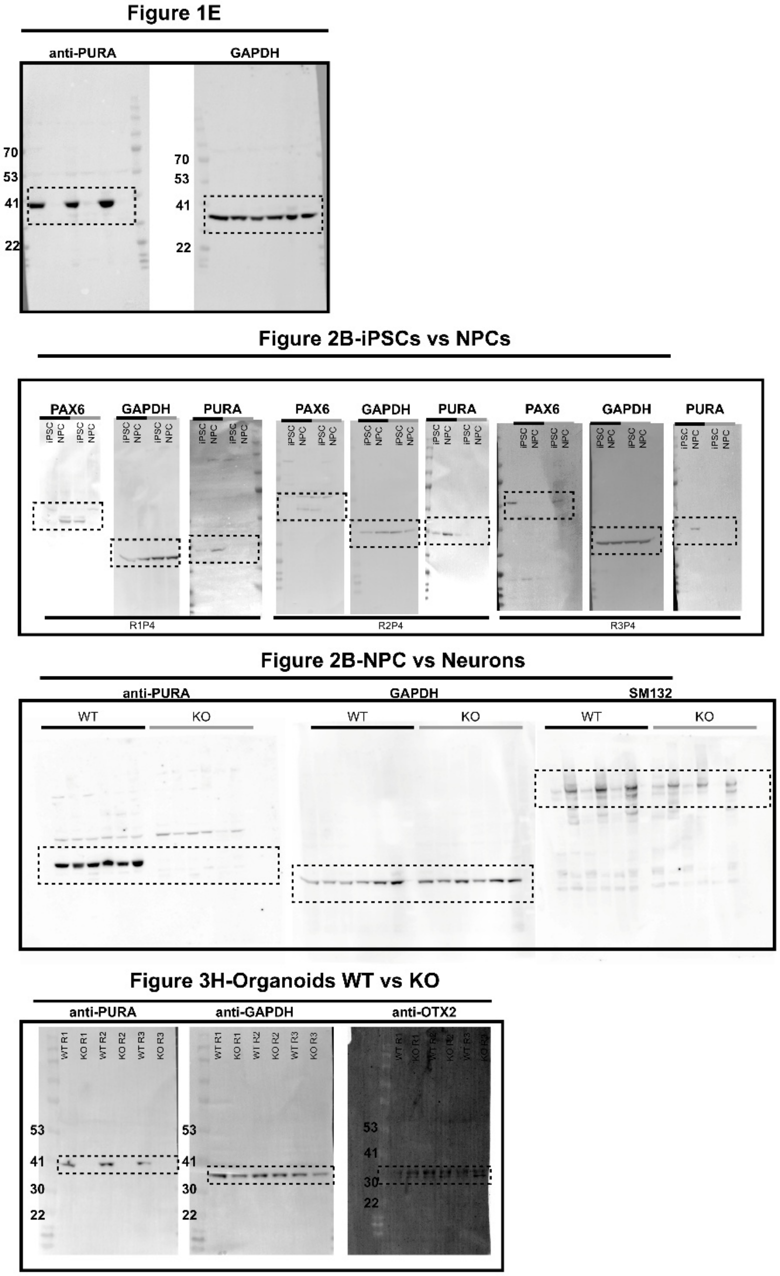


**Supplementary Figure S13 – Uncropped images of Western blots**
